# Body mass index, but not epicardial fat coverage, is associated with the molecular state of human epicardial adipose tissue

**DOI:** 10.64898/2026.12.08.772409

**Authors:** Kedar Aras, Keri Richards, Shubham Gupta, Andrei Alexandru Mircea, Ali Rahnavard, Keith A. Crandall, Igor Efimov

## Abstract

**Objective:** To determine whether BMI and local epicardial adipose tissue (EAT) coverage are associated with the molecular state of EAT and underlying left-ventricular (LV) myocardium.

**Methods:** In this cross-sectional study, paired EAT and LV myocardium from donor hearts, BMI 16 to 49 kg/m^2^ were analyzed by transcriptomics (n = 39), targeted and untargeted metabolomics and targeted lipidomics (n = 47 each) against BMI and EAT coverage. Gene programs were fixed in advance, donor-permutation inference was used, and findings were tested in three public EAT cohorts.

**Results:** BMI was associated with lower adipogenic and fatty-acid programs in EAT (four-cohort combined test, 83 donors, p 0.0035 and 0.0020). EAT coverage was not associated with genes or inflammatory, fibrotic, and electrical programs in either tissue with confidence intervals excluding large effects. EAT and myocardial tissue inflammatory response scores correlated within donors (r 0.60, 95% CI 0.35 to 0.77), unchanged after adjustment for BMI, EAT coverage, and other covariates.

**Conclusions:** BMI and EAT coverage are different exposures. Higher BMI was associated with lower adipocyte-associated expression, whereas EAT coverage did not reflect tissue inflammatory state. EAT and myocardial inflammatory states co-varied within donors, but direct tests are needed to resolve the underlying mechanisms.

**STUDY IMPORTANCE:** *What is already known about this subject?:*

- Epicardial adipose tissue (EAT) serves as an important source of bioactive molecules including adipokines and inflammatory and pro-fibrotic mediators and is hypothesized to promote cardiac diseases including arrhythmias and heart failure, although this remains unestablished.
- Previous studies using molecular data have compared fat depots or disease groups in surgical patients. To our knowledge, no study has compared BMI with a local fat measure at the molecular level in paired tissue across the BMI range.

*What are the new findings in your manuscript?:*

- In paired EAT and left ventricular (LV) myocardium from 39 donor hearts, higher BMI was associated with lower adipogenic and fatty-acid programs in EAT, supported by a combined test across four cohorts (83 donors). EAT coverage was not associated with inflammatory, fibrotic, or electrical programs in either tissue.
- The inflammatory states of the EAT and underlying myocardial tissue were correlated within donors (r 0.60, 95% CI 0.35 to 0.77), unchanged after adjustment for BMI and other covariates.

*How might your results change the direction of research or the focus of clinical practice?:*

- Systemic and epicardial adiposity are different exposures. EAT coverage (surface extent) does not indicate the inflammatory state of EAT or the myocardium, so surface-extent measures of EAT amount should not be construed as measures of local tissue state.
- Whether EAT acts on myocardium needs direct tests such as evaluating EAT secretory effects on myocardium and comparing EAT covered and EAT free myocardium in the same heart. The paired four-layer dataset is public (GSE334029, ST005210).

## INTRODUCTION

Epicardial adipose tissue (EAT) has emerged as a possible link between systemic obesity and cardiovascular diseases^1–3^. While prior research has suggested that EAT can affect cardiac function, the mechanisms remain unelucidated. Owing to its anatomical continuity with the heart and shared microcirculation, EAT can function as a paracrine and endocrine organ enabling EAT and myocardial cross-talk^4^. EAT serves as an important source of bioactive molecules including adipokines and inflammatory mediators that can promote cardiac diseases^5–9^. Obesity has been associated with epicardial adiposity^10^, which in turn has been linked with cardiovascular diseases including CAD^11–14^, arrhythmias^15–20^, and heart failure^21–24^.

EAT accumulation (adiposity) can lead to a pro-inflammatory and pro-fibrotic adipose tissue phenotype, which could potentially promote inflammatory, fibrotic, and electrical remodeling in the underlying myocardium. BMI and EAT are only partly related^10^ and could be treated as separate exposures. Imaging studies have linked EAT amount to cardiovascular outcomes^10,25^. Thus, whether epicardial adiposity can track the molecular state of EAT and the myocardium remains unknown.

Previous studies using molecular data have compared fat depots or disease groups in surgical patients (bypass or valve surgery). EAT and underlying ventricular myocardium from the same site are rarely studied together. One myocardial BMI study used right-atrial appendage tissue without EAT^26^. Studies that compare EAT transcriptomes with obesity or BMI data exist, but they are small and disagree on inflammation^27–29^. There also exists a single-cell atlas describing cross-talk between EAT and myocardium in CAD^30^. However, no study has compared BMI with a local fat measure at the molecular level in paired tissue across the BMI range.

Paired EAT and LV basal-anterior myocardium from donor human hearts (not used for transplantation), BMI 16 to 49 kg/m^2^, outside the selection of surgical cohorts, were analyzed by transcriptomics, targeted and untargeted metabolomics, and targeted lipidomics against BMI and EAT coverage (surface extent) measured from photographs. Gene programs were fixed in advance, donor-permutation inference was used, and the findings were tested for replication using publicly available cohorts. We sought to answer four questions including: First, which programs in EAT are associated with BMI, and do they replicate? Second, is EAT coverage associated with inflammatory, fibrotic, or electrical programs in either tissue? Third, are the inflammatory states of the two tissues correlated within donors? Fourth, are the metabolome and lipidome associated with either exposure?

## METHODS

### Donor Human Tissue Procurement

The Institutional Review Board at the George Washington University determined (24 July 2018) that the study does not meet the definition of human subjects research (de-identified donor tissue). Research authorization was also obtained through Washington Regional Transplant Community (WRTC) in Washington, DC. The study was conducted in accordance with the Declaration of Helsinki. Of the 59 procured de-identified donor human hearts (all available tissue; no sample-size calculation; December 2018 to April 2021), 39 contributed to transcriptomics, and 47 to metabolomics (n=39 for targeted myocardial metabolomics) and lipidomics, with 34 for both (**Figure 1C**; **Table S1**; **Figure S1**; **Supporting Methods S1**).

**Figure 1.**
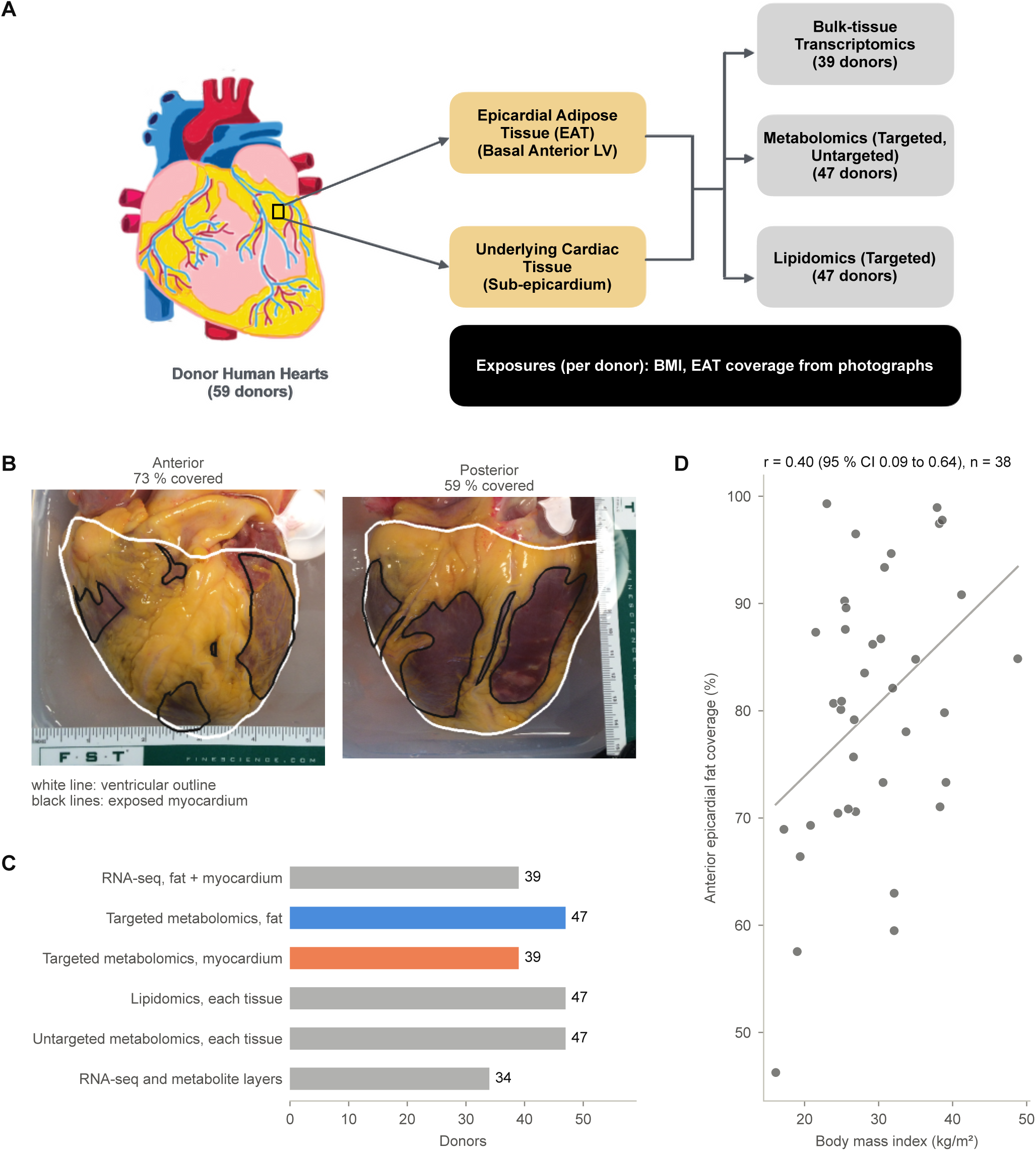
Design and Exposures. **A)** Study design. **B)** Representative photographs with manually drawn masks from D06 with 73% anterior, 59% posterior epicardial adipose tissue (EAT) coverage. White lines = ventricular outline, black lines = exposed myocardium. **C)** Donors per layer. Transcriptomics (n=39), Targeted Metabolomics: EAT (n=47), Myocardium (n=39, after 8 failed injections, see Figure S5A), Untargeted Metabolomics (n=47, each tissue), and Targeted Lipidomics (n=47, each tissue). 34 donors with both RNA-seq and metabolite data. **D)** Exposures: BMI against EAT anterior coverage. Pearson r 0.40 (95% CI 0.09 to 0.64, n=38, D17 had no mask). Gray line represents the least squares fit.

### Tissue Sampling and EAT Coverage Characterization

Tissue samples were collected from the left ventricular anterior basal region and separated into EAT and myocardium followed by flash freezing and storage at −80 °C for subsequent omic studies. Anterior and posterior EAT coverage was quantified using freehand MATLAB masks drawn on the photographs (by the first author before and independently of any molecular data analysis). EAT coverage was defined as percentage of ventricular surface (below the atrioventricular groove) covered by fat. Thus, EAT coverage = 100 x (1 – exposed-myocardial pixels/ ventricular-surface pixels). We used anterior EAT coverage for analysis in congruence with the tissue collection site. Independent checks of the masks against photographs were performed using color classification and returned no gross errors (r 0.86 anterior, r 0.93 posterior; **Figure S2**; **Supporting Methods S2**).

### Omics Data Generation

Adipose and myocardial derived RNA were sequenced (2 × 101 bp reads) on Illumina NovaSeq 6000. Targeted metabolomics was performed using QTRAP 7500 LC-MS/MS System (SCIEX, MA, USA). Targeted lipidomics was conducted using QTRAP 5500 (SCIEX) with the Lipidyzer panel. Untargeted metabolomics was performed using Waters Xevo G2 QToF (Waters Corporation, Milford, MA, USA) (**Supporting Methods S3**).

### Design and Inference Principles

Each donor had one EAT and one myocardial tissue sample. The two tissue types were analyzed separately. BMI and anterior EAT coverage (continuous) were the primary exposures (anterior coverage overlies the sampled site), whereas posterior EAT coverage was treated as the secondary exposure. Every model included sex and age as covariates. Additional covariates were included only in named sensitivity analyses. The script documentation headers specified decision rules before analysis. We chose permutation testing to assess effects on genes, metabolites and lipids by shuffling exposures among donors, while keeping data fixed.

Significance was set at α = 0.05. For genes, multiple testing correction was done using Benjamini–Hochberg reported at FDR < 0.1. For gene-program and lysophospholipid permutation tests, the p-value was reported as two-sided, centered on the permutation median. The metabolome and lipidome tests counted nominally associated features, and their p-value was reported as one-sided by construction, as was the combined test. For replication, the evaluation was one-sided in a pre-specified direction with one-sided reported p-value. Bonferroni threshold of 0.017 (0.05/3) across the three primary gene programs and 0.025 (0.05/2) for the two primary programs of the combined test (oxidative phosphorylation secondary).

### Transcriptome

Gene-level tests used DESeq2 and program-level tests used limma-voom moderated t-statistics. Per tissue analysis was modeled as age, sex, and exposure, with age and BMI centered. Low-count genes were removed with edgeR. Results were reported from program-level tests. An initial class-based analysis of these transcriptome data was reported in a doctoral dissertation^31^. The present analysis was independent and used continuous exposures.

MSigDB Hallmark along with curated lists of fibrosis (22 genes), electrical (34 genes), and cell markers were used for profiling. The per-gene moderated t-statistic was computed using limma-voom and the gene set statistic was calculated as the difference between the average t-statistic of the target gene set and the average t-statistic of all tested genes. The Smith procedure, as described by Winkler et al.^32^ was employed for analysis and entailed EAT coverage or BMI regression, residualizing the exposure on the age and sex covariates (2000 permutations for BMI, 500 for EAT coverage).

TMM log2 CPM matrix was residualized for each gene on age and sex. Each gene’s residuals were z-scored across donors. The program score was computed as mean z over the genes within each set and correlated against exposure. EAT and myocardial tissue coupling was evaluated using each donor’s EAT inflammatory and myocardial remodeling scores by calculating the Pearson r with 95% CI. Background null was implemented by evaluating the same EAT score against 2000 random myocardial gene sets of equal size. Covariate robustness check was performed by adding covariates singly and jointly. A robustness check was performed with leave-one-donor-out (LOO) validation. Tissue composition was analyzed by using marker scores from the single nucleus epicardial adipose reference^30,33^. The adipogenic and fatty-acid program scores were adjusted for the adipocyte score.

Sensitivity analysis was run using T2T-CHM13 reference, n=40 donors (D55 was included for EAT only), and the risk factor analysis (hypertension and CAD; **Figure S3**). Further sensitivity analyses (exclusion of structural heart disease, BMI group contrast, transformed BMI, exclusion of the two highest-BMI donors) are given in **Supporting Methods S4**. Coverage results were repeated with posterior EAT coverage, with adjustments for BMI, and without donors with structural heart disease (n=32; **Figure S4**). Three other cohorts (GSE263644^34^, n = 20; GSE179455^35^, n = 14; and GSE125856^36^, n = 10) were used for replication and combined testing. Stouffer’s Z-score method weighted by √*n* was used to aggregate the per-cohort empirical statistics (p from the permutation null of the combined statistic).

### Targeted Metabolome and Lipidome

Differential metabolomics and lipidomics analysis per tissue was run using per-sample median normalized log_2_ values (metabolites only) with a limma model controlling for age, sex, and exposure. Inference tested whether the count of nominal features (p < 0.05) exceeded a null from 1000 shuffles. The targeted metabolites shuffled the exposure, the lipids shuffled the covariate block, and the Smith procedure gave the same conclusions. Individual lipid log_2_ values were averaged within each lipid class per sample. LPC and LPE were the pre-specified classes. The class level values were then passed through the per-tissue limma model and the same permutation test (**Supporting Methods S5**).

### Untargeted Metabolome

XCMS^37^ full feature tables (4,876 EAT features and 2,510 myocardial features) were processed by first replacing zero or missing values with half the feature’s minimum, then applying QC-LOESS drift correction, followed by quantile normalization (**Figure S5**). Finally, the data was transformed to logarithmic scale. Statistical inference was evaluated like that for targeted data with per-tissue limma model and 500-run permutation test (shuffling the exposure, same scheme as the targeted metabolites).

Human Metabolome Database and LIPID MAPS were used for accurate mass-based putative identification of metabolites and performed at MSI Level 3. MSE fragment check was performed to search for the class headgroup fragment co-eluting with each candidate. A threshold rule was enforced that the class headgroup fragment must have a chromatographic apex within 0.05 minutes of the precursor and peak-shape profile correlation r ≥0.8. The target fragment’s co-elution metrics were compared against all other features in the same window. This led to confirmation of 10 lysophospholipid species at class-level MSI Level 2 (**Table S2**). The 88 LPC/LPE-candidate features were tested as a set against EAT anterior coverage with the same set statistic as the gene programs. The coverage was shuffled among donors 1000 times with a two-sided p-value. The test was run in all donors with coverage (n=44) and in donors without structural heart disease (n=38) (**Supporting Methods S6**).

### Software and Data

The data analysis environments include R (4.4.1) and Python (3.9.6). Core libraries and packages used include DESeq2 (1.46.0), limma (3.62.2), and edgeR (4.4.2), msigdbr (26.1.0), org.Hs.eg.db (3.20.0), ProteoWizard (4.0).

## RESULTS

### Cohort Design and Exposures

**Figure 1A** shows the cohort design and the exposures used for this study. **Figure 1B** shows an example of anterior (73%) and posterior (59%) EAT coverage from manually drawn masks from a representative donor (D06, BMI = 39.1 kg/m^2^). BMI ranged from 16.1 to 48.8 kg/m^2^ (median 26.9 kg/m^2^, n = 39) across the transcriptomics donor cohort. EAT anterior coverage ranged from 46.3 to 99.3% (median 80.8, interquartile range 70.9 to 89.1, n = 38, D17 had no coverage mask available). Limited banked tissue availability and failed QC (e.g., EAT RIN scores, failed library preparation, failed injections) resulted in varying cohort sizes for the different omics layers (**Figure 1C**). The donor characteristics are summarized in **Table 1**. Twenty-six of 39 donors were donors after brain death. BMI and EAT coverage were only moderately related (r 0.40; 95% CI 0.09 to 0.64, n = 38; **Figure 1D**) and were therefore treated as separate exposures. There was a strong correlation between anterior and posterior EAT coverage (r 0.76, n = 38; **Figure S2B**). Donors with hypertension (+5.89 kg/m^2^, p 0.012) had higher BMI (**Figure S3E**). CAD showed a larger difference (+8.76 kg/m^2^, p 0.17, n = 6) that was not significant. However, BMI was not associated with age, sex, diabetes or smoking.

**Table 1.** Donor characteristics.

| **Characteristic** | **Transcriptome set<br>(n = 39)** | **Metabolite layers set<br>(n = 47)** |
|---|---|---|
| Donors, n | 39 | 47 |
| Age, years: mean ± SD (range) | 52.5 ± 11.5 (18.0–73.0) | 52.1 ± 11.1 (18.0–73.0) |
| Female sex, n (%) | 20 (51 %) | 29 (62 %) |
| Race or ethnicity: White, n<sup>a</sup> | 21 | 23 |
| Race or ethnicity: Black, n | 8 | 12 |
| Race or ethnicity: Asian, n | 5 | 6 |
| Race or ethnicity: Hispanic, n | 4 | 4 |
| Race or ethnicity: Other, n | 0 | 1 |
| Race or ethnicity: not recorded, n | 1 | 1 |
| BMI, kg/m<sup>2</sup>: mean ± SD (range) | 29.1 ± 7.3 (16.1–48.8) | 29.3 ± 7.0 (16.1–45.8) |
| BMI under 18.5, n | 2 | 2 |
| BMI 18.5–24.9, n | 8 | 10 |
| BMI 25–29.9, n | 12 | 15 |
| BMI 30 or above, n | 17 | 20 |
| Anterior coverage, %: median (IQR)<sup>b</sup> | 80.8 (70.9–89.1); n = 38 | 81.5 (71.0–89.8); n = 44 |
| Posterior coverage, %: median (IQR)<sup>b</sup> | 77.0 (65.1–81.1); n = 38 | 75.1 (66.2–81.0); n = 44 |
| Hypertension, n / known (%)<sup>c</sup> | 19 / 38 (50 %) | 21 / 45 (47 %) |
| Coronary artery disease, n / known (%) | 6 / 37 (16 %) | 10 / 44 (23 %) |
| Diabetes, n / known (%) | 7 / 38 (18 %) | 10 / 45 (22 %) |
| Smoking, n / known (%) | 18 / 38 (47 %) | 23 / 45 (51 %) |
| Cause of death: brain death, n<sup>d</sup> | 26 | 33 |
| Cause of death: head trauma, n | 8 | 8 |
| Cause of death: stroke, n | 2 | 3 |
| Cause of death: anoxia, n | 2 | 1 |
| Cause of death: donation after circulatory death (DCD), n | 0 | 1 |
| Cause of death: not recorded, n | 1 | 1 |
| Cardiac history: myocardial infarction or ischaemic disease, n<sup>e</sup> | 3 | 5 |
| Cardiac history: atrial fibrillation or flutter, n | 5 | 3 |
| Cardiac history: sinus tachycardia, n | 6 | 7 |
| Cardiac history: left ventricular hypertrophy, n | 3 | 3 |
| Cardiac history: heart failure or cardiomyopathy, n | 1 | 1 |
| Cardiac history: valve disease, n | 2 | 2 |
| Cardiac history: normal or none recorded, n | 23 | 26 |
| LV ejection fraction: median (range); n recorded | 0.57 (0.15–0.70); n = 16; below 0.40: 2 | 0.55 (0.15–0.70); n = 21; below 0.40: 4 |
| Structural heart disease (infarction, heart failure or ejection fraction below 0.40), n<sup>f</sup> | 6 | 7 |

Abbreviations: BMI, body mass index; DCD, donation after circulatory death; IQR, interquartile range; LV, left ventricular; SD, standard deviation.
<sup>a</sup> As recorded in the donor history, where race and Hispanic ethnicity share one field; a group with a single donor is shown as Other.
<sup>b</sup> Percentage of the ventricular surface below the atrioventricular groove covered by epicardial fat, from masks drawn on the heart photographs; donors with a usable photograph.
<sup>c</sup> Applies to the four comorbidity rows: donors with the condition / donors for whom the item was recorded.
<sup>d</sup> Categories as recorded in the donor history.
<sup>e</sup> A donor can appear in more than one cardiac history row.
<sup>f</sup> These donors were removed in the structural-disease sensitivity analyses.

### BMI and Gene Programs in EAT and Myocardium

**Figure 2A** highlights the association between BMI and gene programs in EAT. Higher BMI was associated with lower adipogenic and fatty acid programs in EAT. The effect sizes (set statistic, mean t, n=39) and the donor permutation p (primary inference, set statistic) for the top three gene programs included adipogenesis (−1.13, p 0.031), fatty-acid metabolism (−0.72, p 0.082), and oxidative phosphorylation (−0.69, p 0.35). Neither passed the 0.017 threshold. The within-cohort support was strongly affected by two donors D57 (BMI = 48.8 kg/m^2^) and D10 (BMI = 41.2 kg/m^2^). Without D57 (adipogenesis p 0.085, fatty-acid metabolism p 0.16, oxidative phosphorylation 0.53), and without D57 and D10 (adipogenesis p 0.20, fatty-acid metabolism p 0.27, oxidative phosphorylation p 0.66), the direction of these gene programs stayed negative but was not statistically significant. The association was, however, supported by the four-cohort combined test (see below).

**Figure 2.**
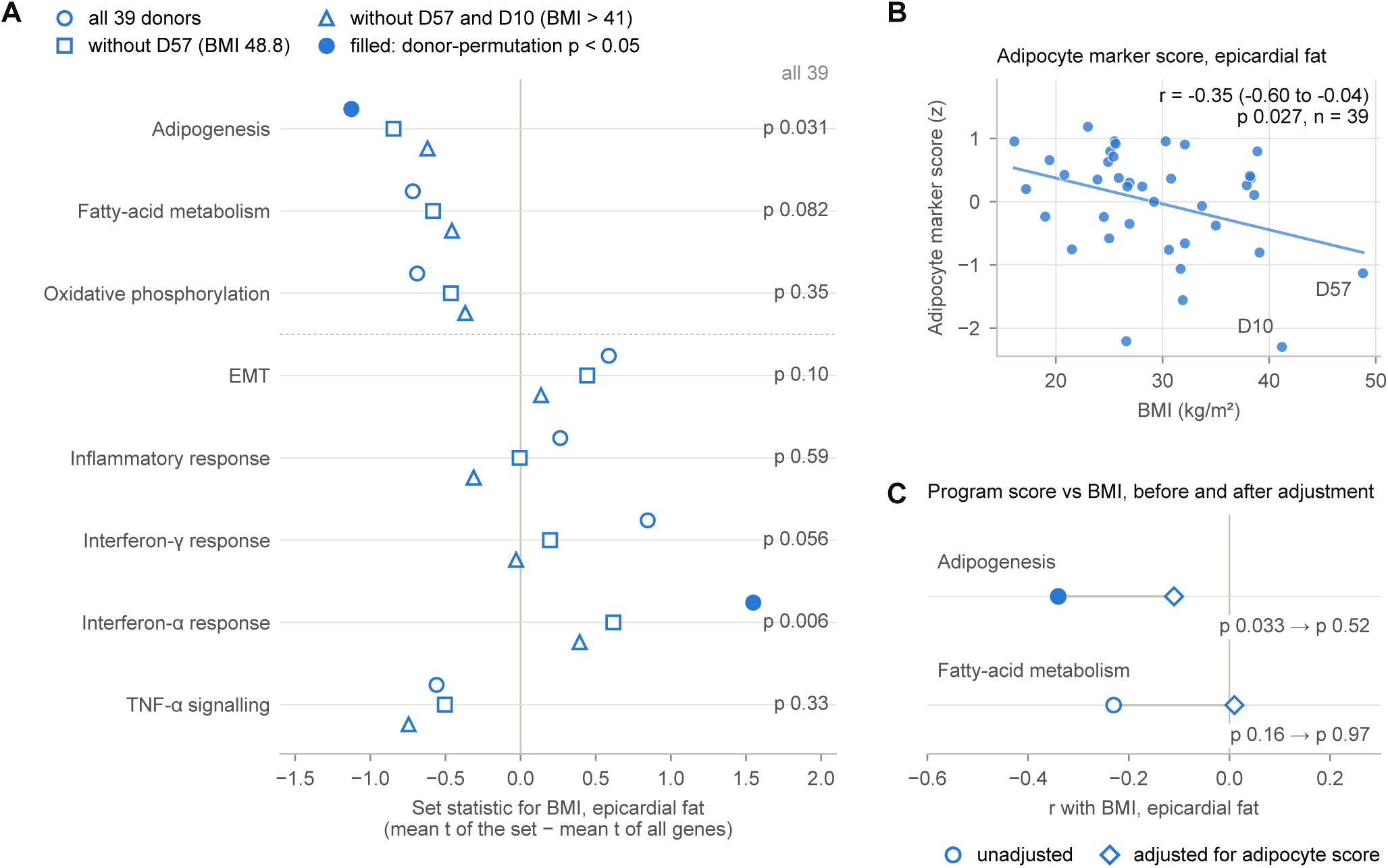
BMI and Gene Programs in EAT. **A)** Gene set statistic (mean moderated t of the set minus the mean t of all genes) for eight programs in three donor sets including all 39 donors, donor set without D57, and donor set without D57 and D10. The permutation scheme entailed 2000 permutations, with BMI shuffled among donors and reported as two-sided p. Filled = p < 0.05; circle, square and triangle = all 39 donors, without D57, and without D57 and D10. **B)** Adipocyte marker score (r −0.35, n=39) against BMI. **C)** Gene program scores against BMI before and after adjustment for adipocyte score (11 adipogenesis and 6 fatty-acid metabolism genes shared with the adipocyte marker set were removed from the program score before adjustment).

**Figure 2B** depicts the association between adipocyte marker score (derived from single-nuclei reference dataset) and BMI. The adipocyte score fell with BMI (r −0.35, 95% CI −0.60 to −0.04, p 0.027, n = 39; r −0.19, p 0.25 without D57 and D10, n = 37). Adjusting for adipocyte score attenuated the gene program associations with BMI to near zero (**Figure 2C**) including for adipogenesis (r −0.34, p 0.033 → r −0.11, p 0.52) and fatty-acid metabolism (r −0.23, p 0.16 → r +0.01, p 0.97). While lower adipocyte expression was associated with higher BMI, bulk-tissue transcriptomics is unable to separate a lower share of adipocyte signal from lower expression within adipocytes.

Interferon-α was positive with higher BMI (p 0.006, n = 39), but not without D57 (p 0.20). Inflammatory response (p 0.59) could not be statistically associated with higher BMI unlike the findings reported in the replication cohort GSE179455 (higher inflammation in the obesity group). However, given the relatively small cohort size, donor management, sampling site, and differences between surgical patients and deceased donors, the association between upregulated inflammatory response and higher BMI may exist but remains unresolved.

Myocardial oxidative phosphorylation, adipogenesis, and fatty-acid metabolism were lower with BMI (set statistic −1.64, −0.88, −0.84; donor permutation p 0.024, 0.007, 0.015; **Figure S6A**). Without D57 and D10, only adipogenesis (p 0.046) was statistically significant, whereas fatty-acid metabolism (p 0.10) and oxidative phosphorylation (p 0.29) were not. Oxidative phosphorylation score tracked the cardiomyocyte marker score (r 0.84, falling to 0.52 without D10; **Figure S6C**). EAT 574 and myocardium 146 genes at FDR < 0.1 (n = 39). When hypertension and CAD were included as covariates, only 2 myocardial genes remained (FDR < 0.1). No external cohort was available for replication.

### Replication and Combined Test

**Figure 3A** shows the per-cohort z scores for the three gene programs including EAT adipogenesis, EAT fatty-acid metabolism, and EAT oxidative phosphorylation. For fatty-acid metabolism and adipogenesis, the z-scores were −1.77 and −2.28 respectively from our study, −2.28 and −1.64 from GSE263644, −2.18 and −2.01 from GSE179455, and +1.13 and +1.50 from GSE125856 (which went in the opposite direction but was included in the combined test). For the combined test (83 donors and four cohorts), fatty-acid metabolism (z −2.83, one-sided p 0.0020) and adipogenesis (z −2.67, p 0.0035) were below the Bonferroni threshold of 0.025. However, oxidative phosphorylation (z −1.52, p 0.064) did not meet the threshold. **Figure 3B** highlights the sensitivity results for fatty-acid metabolism (p 0.013 < 0.025) and adipogenesis (p 0.073) based on external cohorts (excluding our study). With D57 and D10 removed from our cohort, the four-cohort combined test remained significant (fatty-acid metabolism p 0.009, adipogenesis p 0.0250, at the 0.025 threshold). The association was not shown to be specific to EAT (**Figure 3C**). Thymic and mediastinal fat trended in the same direction as EAT but were not significant (p 0.22 to 0.75). However, subcutaneous fat did not follow the same pattern.

**Figure 3.**
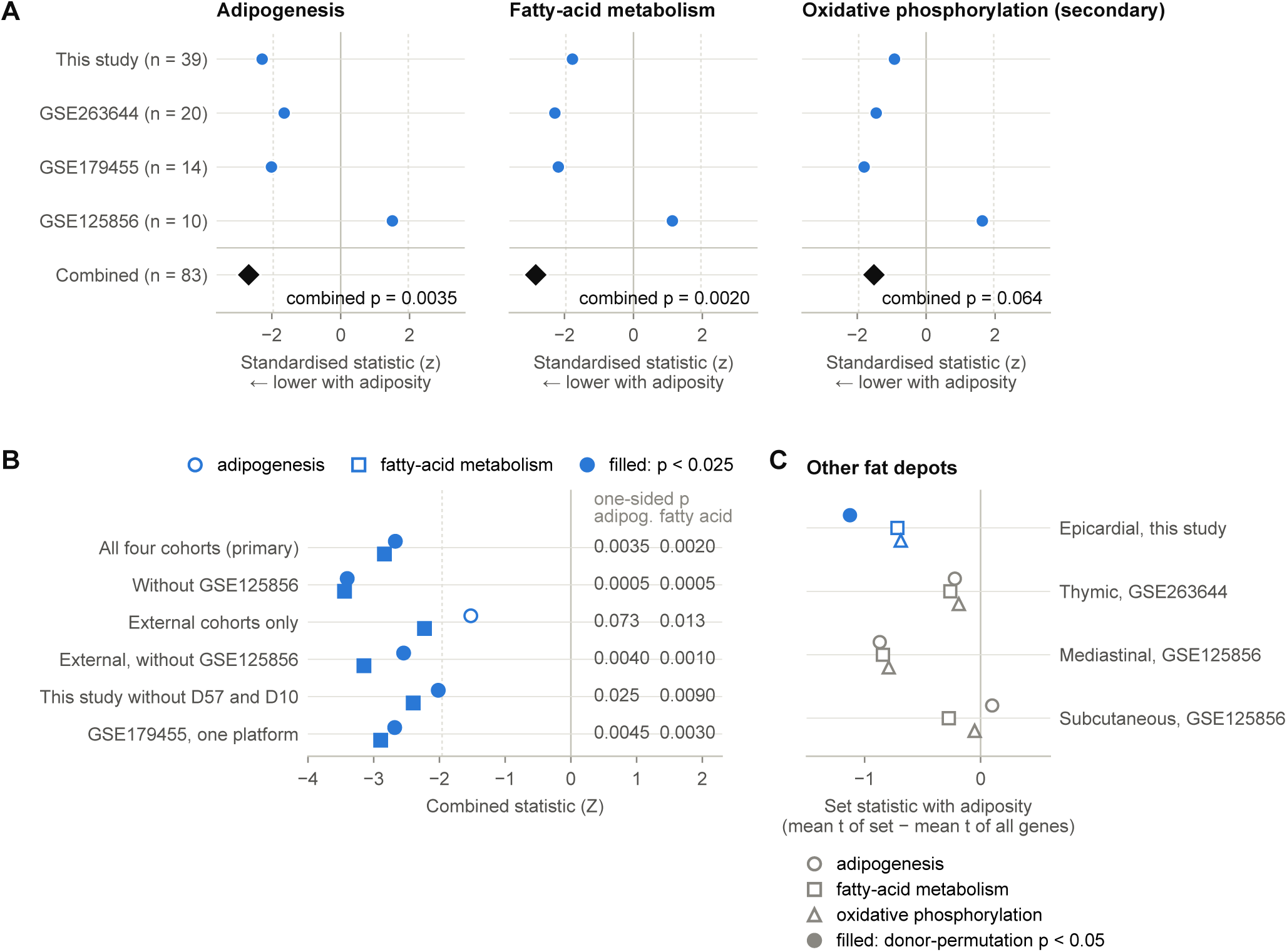
Replication and Combined Test. **A)** Per-cohort standardized statistic (z) for three programs and the combined test. Per-cohort z = (observed – null mean)/ null SD. Stouffer combination weighted by √*n*. Four cohorts with total of 83 donors. One-sided p in the pre-specified direction (lower with adiposity). Bonferroni threshold set at 0.025. **B)** Combined test with sensitivity analysis which includes without GSE125856, external cohorts only, external cohorts without GSE125856, our dataset without donors D57 and D10, and GSE179455 on one platform. **C)** Other fat depots including mediastinal and subcutaneous (GSE125856), thymic (GSE263644). Gene set statistic with donor permutation p. Thymic values are per BMI unit, whereas values are contrasts between obesity and lean groups. We compared directions and not sizes.

### EAT Coverage and Gene Programs

**Figure 4A** shows the gene set statistic for 16 programs in both EAT and myocardium associated with EAT coverage (anterior). No gene met the FDR < 0.1 threshold in either tissue. No gene programs were associated with EAT coverage. In case of EAT, the permutation p was between 0.074 to 0.94 for EAT coverage alone and between 0.062 and 0.95 when adjusted for BMI. Likewise for myocardium, the p range was between 0.43 to 0.98 for EAT anterior coverage, and between 0.34 and 0.99, when adjusted for BMI. The lowest p value was associated with T-cell markers in EAT (p 0.074, negative). **Figure 4B** shows the effect sizes of gene set correlation associated with EAT coverage in both tissues. The correlations with EAT coverage were small and their intervals excluded large effects (no upper confidence limit above +0.46). This includes EAT inflammatory response (r +0.06, 95% CI −0.27 to +0.37), EAT fibrosis (r +0.01, 95% CI −0.31 to +0.33), myocardial inflammatory response (r +0.02, 95% CI −0.30 to +0.34), myocardial fibrosis (r +0.07, 95% CI −0.26 to +0.38), and myocardial electrical genes (r +0.02, 95% CI −0.30 to +0.34). **Figure 4C** shows the EAT inflammatory response score against both exposures. No gene set was below 0.05 in any of the comparisons (128 permutation tests) including for EAT anterior coverage, adjusted for BMI, structural disease exclusion (n = 32), and EAT posterior coverage, in the two tissues (**Figure S4**). At cohort size of n = 38, only a correlation of about 0.44 was detectable at 80% power.

**Figure 4.**
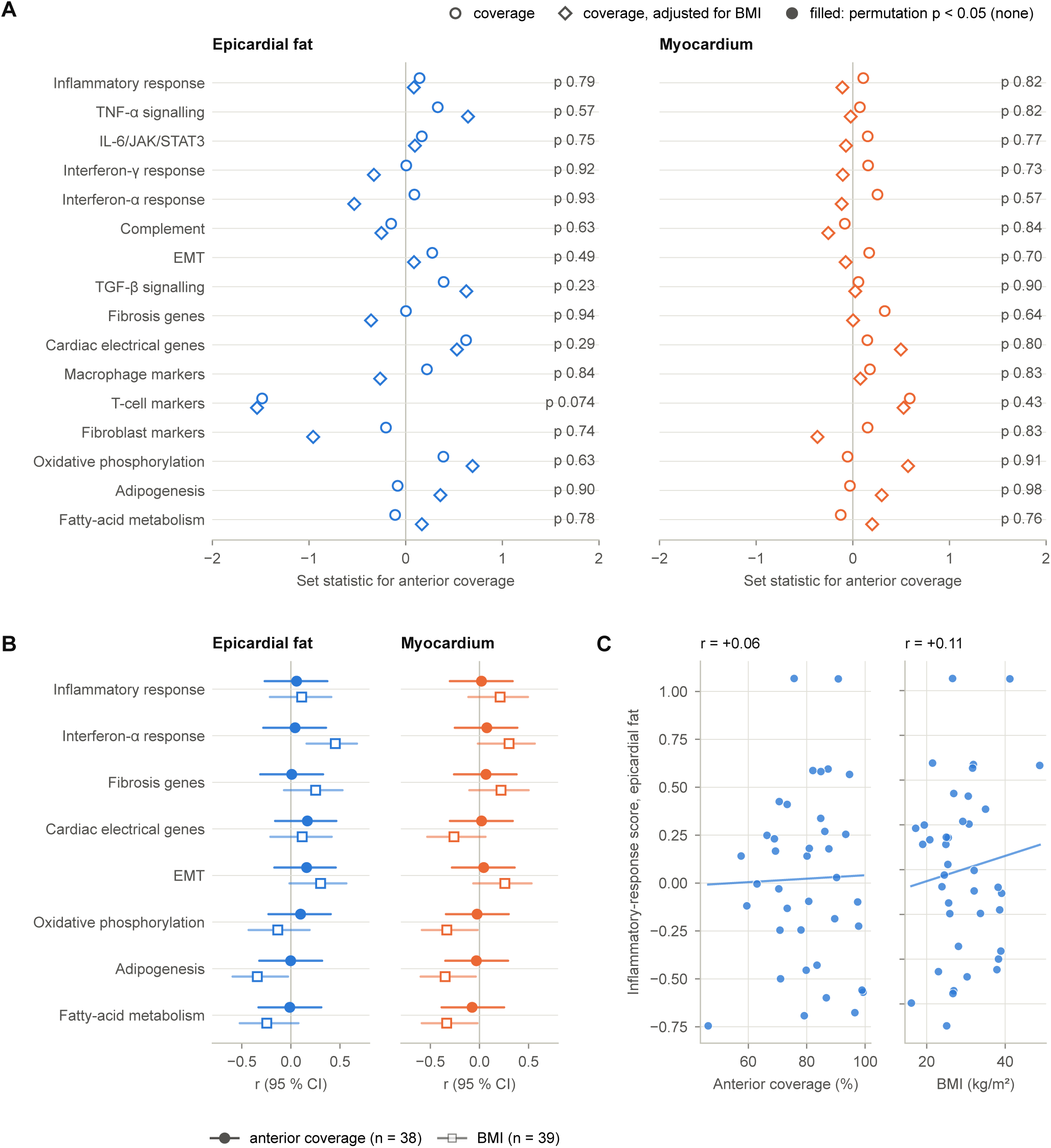
EAT Coverage and Gene Programs. **A)** Gene set statistic for 16 programs, EAT anterior coverage, and EAT anterior coverage adjusted for BMI, in both EAT and myocardial tissues (n=38). Open circle = EAT anterior coverage, diamond = EAT anterior coverage adjusted for BMI, filled = p < 0.05 (none are). The permutation scheme entailed 500 permutations, with EAT anterior coverage shuffled among donors with age and sex (and BMI, in the adjusted run) held fixed; two-sided p. The printed p is for EAT coverage, unadjusted for BMI. **B)** The printed r is partial Pearson r (age and sex removed from score and exposure) for EAT anterior coverage (n=38) beside BMI (n=39). **C)** EAT inflammatory score against EAT anterior coverage and against BMI. The scores are age and sex residualized.

In exploratory analyses of metabolome and lipidome data, EAT coverage (not BMI) was nominally associated with EAT targeted metabolome (99 of 349 nominal, permutation p 0.021) and EAT untargeted metabolome (1384 of 4876, p 0.010). However, the untargeted metabolome result fell to chance level once total intensity was included as a covariate (**Figure S7E**). EAT coverage was associated with lower lysophospholipid features (**Figure S8D**) in the EAT and the association weakened but persisted in the same direction after the same intensity adjustment (**Figure S7F**). Neither EAT coverage nor BMI was associated with EAT or myocardial targeted lipidome.

### EAT and Myocardial Tissue Coupling

**Figure 5A** shows the EAT versus myocardial inflammatory response score (r +0.60, 95% CI +0.35 to +0.77, n=39). The correlation was unchanged with eight covariates (r +0.60), and leave-one-donor-out r ranged from +0.51 to +0.64. None of the 2000 random myocardial gene sets of the same size reached +0.60. However, random co-expressed gene sets reached a median r of 0.48 (95^th^ percentile 0.74). Adding anterior coverage alone changed r by no more than 0.08. Cross-tissue correlation was general in these donors: the same gene correlated between the tissues at median r 0.34 and all 50 Hallmark programs co-varied (median 0.47). **Figure 5B** shows the EAT inflammation versus five myocardial scores (inflammatory response, fibrosis, EMT, cardiac electrical, and oxidative phosphorylation) with age and sex removed and with eight covariates. In the exploratory analyses, the correlations of EAT inflammation with myocardial fibrosis (+0.38 → +0.23), electrical (−0.46 → −0.26) and oxidative phosphorylation (−0.49 → −0.23) scores weakened with covariates (p 0.16 to 0.22; **Figure S9**). Local signaling and a shared systemic state (brain death in 26 of 39 donors) could not be separated in this study.

**Figure 5.**
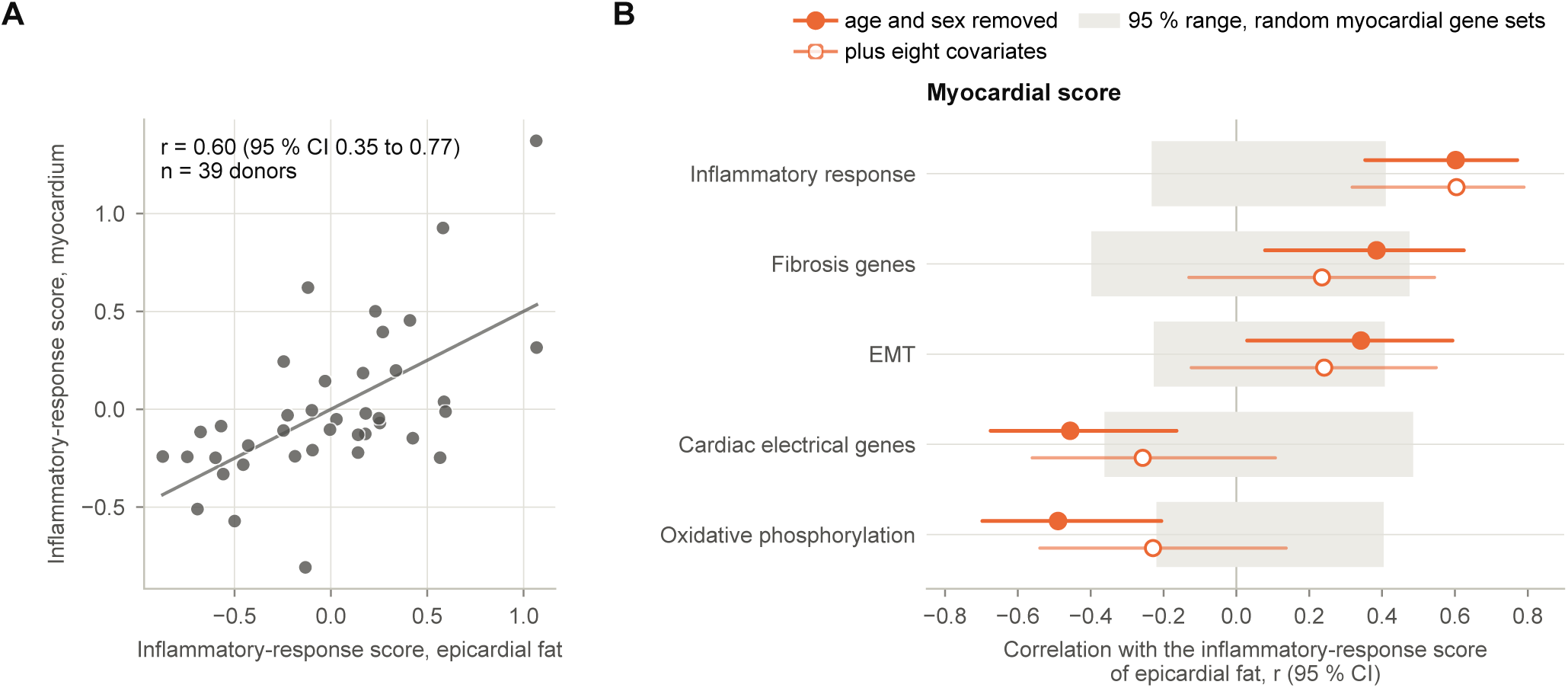
EAT and Myocardial Tissue Coupling. **A)** EAT versus myocardial inflammatory-response score. Pearson r 0.60 (95% CI 0.35 to 0.77, n=39). **B)** Five myocardial scores (inflammatory response, fibrosis, EMT, electrical, and oxidative phosphorylation) with age and sex removed and with eight covariates, against random-set ranges. Filled = age and sex removed, open = plus eight covariates (BMI, cause of death: brain death vs other, unique mapping % of EAT library, unique mapping % of myocardial library, no-feature read fraction of the EAT library, no-feature read fraction of the myocardial library, an adipocyte marker score in myocardium, a cardiomyocyte marker score in EAT). Gray bars = 95% range of r for 2000 random myocardial gene sets of the same size.

## DISCUSSION

The key findings from this study were as follows: First, BMI was associated with lower EAT adipogenic and EAT fatty-acid programs and the findings were supported by a four-cohort combined test. Second, EAT coverage was not associated with any gene programs. Confidence intervals excluded large effects, but small effects could not be ruled out. Third, EAT and myocardial tissue inflammatory response scores correlated within donors. Fourth, exploratory analyses suggested that EAT targeted and untargeted metabolome data was nominally associated with EAT coverage (not BMI), which could largely be explained by sample-wide intensity. However, lower lysophospholipid features weakened but kept direction with higher EAT coverage adjusted for intensity covariate.

Higher BMI was associated with lower adipocyte-associated expression (derived from single nuclei reference atlas). However, adjusting for adipocyte score weakened the association. While bulk tissue is unable to separate a lower share of adipocyte signal from lower expression within adipocytes, it is consistent with changes in adipose tissue in obesity (increased BMI linked to impaired adipogenesis^38,39^ and lower fatty-acid metabolism^39,40^). BMI signature was not shown to be specific to EAT as other fat depots including thymic and mediastinal fat also pointed in the same direction, however, subcutaneous fat did not. In our cohort, the BMI association was largely influenced by donors with BMI > 41 kg/m^2^. Importantly, the combined test supported the association even without the two high BMI donors. The EAT fatty-acid metabolism association with BMI held in the external cohorts. The combined test did not support BMI association with EAT oxidative phosphorylation. While the GSE179455 cohort supported higher inflammation in the obesity group, we could not replicate it based on our cohort. As such, that claim remains unresolved based on our study. Myocardial oxidative phosphorylation, adipogenesis, and fatty-acid metabolism were lower with BMI, but largely depended on the two donors and only adipogenesis survived without the high BMI donors. When hypertension and CAD were included as covariates, only 2 myocardial genes remained significant. The lower myocardial oxidative phosphorylation also tracked with cardiomyocyte score but could not be replicated due to unavailability of any external cohort and as such the results remain hypothesis generating. In surgical cohorts, EAT inflammation was higher with obesity and diabetes^27^, and right-atrial innate immunity pathways were higher at BMI > 32 with a biphasic BMI relation^26^. In donor EAT and LV, inflammation rose with BMI only where it depended on the highest-BMI donors. Tissue, disease selection, and BMI range may explain the differences.

EAT coverage was not associated with any gene programs in either tissue including EAT and myocardial inflammatory response, EAT and myocardial fibrosis, and myocardial electrical genes. This study could only detect r 0.44 at 80% power. Even so, the correlations with EAT coverage were small and their intervals excluded large effects. EAT coverage is a measure of surface extent and had a compressed range (interquartile 70.9 to 89.1%) which could also contribute to its limitation as an index for EAT at the sampled site. Non-fat myocardium was not available for this cohort (fat-covered in most hearts). EAT coverage may be a weak proxy at the sampled site or the local EAT amount may not drive these gene programs. Which of these applies cannot be resolved from this study.

EAT coverage (not BMI) was nominally associated with EAT metabolome. However, the excess of nominal untargeted features associated with coverage fell to chance level, when adjusted for sample wide intensity. EAT coverage was associated with lower EAT lysophospholipid features, that weakened but persisted in the same direction after intensity adjustment. Tissue biopsy composition could also be an explanation for these associations as tissue mass was not normalized. Neither EAT coverage nor BMI was associated with EAT or myocardial targeted lipidome. The metabolome findings are presented as exploratory in nature.

We found EAT and myocardial tissue coupling that was robust to covariates and leave-one-out. However, the correlation between the two tissues was extended to most genes and programs (Results) in these donors. We could not claim local EAT-myocardial correlations as local signaling could not be separated from the systemic state amongst donors (brain death in 26 of 39 donors) and there was no remote tissue (myocardial tissue without overlying EAT) available for analysis.

EAT coverage as a measure of surface extent was an inherent study limitation. The banked tissue used for this cohort also was limited to one sampled site. Beyond these limitations, the study also was constrained by bulk-tissue omics, eight failed myocardial metabolomics injections, annotation levels (MSI levels 2-3), tissue mass not normalized, and small replication cohorts. The donor state (brain death donors), sparse clinical history, and cohort size (with two donors above BMI 41 kg/m^2^) were other limitations that affected the study analysis. Most of these limitations are being addressed through our ongoing research with a different study design, including within-heart comparisons of fat-covered and fat-free myocardium, as well as assessment of EAT secretome profile and its effects on cardiac electrophysiology.

In summary, BMI and local fat extent (EAT coverage) are different exposures, and only BMI was associated with the molecular state of EAT. Higher BMI was associated with lower adipocyte-associated expression, whereas EAT coverage was not associated with inflammatory, fibrosis or electrical states in the fat or the myocardium. EAT and myocardial inflammatory states co-varied within donors, but direct tests are needed to resolve the underlying mechanisms.

## Supporting information

Supplementary Data - donor metadata (Table S1)

Supplementary Data - untargeted annotation, epicardial fat

## ACKNOWLEDGEMENTS

We thank Anna Gams for help with tissue collection and Ancha Baranova for supervising the dissertation analysis. Claude (Anthropic) was used (October-November 2026) to develop the analysis and plotting code, data and literature verification, and manuscript audit. The upstream processing (read alignment, XCMS, the core’s quantitation) was not AI-assisted. All AI code was tested and verified by the authors, who take full responsibility for the content of this manuscript.

## DATA AVAILABILITY

The multiomics raw and processed datasets are deposited in public repositories including GEO Accession GSE334029^41^, and Metabolomics Workbench^42^ ST005210^43^ (DOI: 10.21228/M80G47). The complete statistical pipeline including analysis code, pre-specified script headers, design matrices, and custom gene lists is available at https://github.com/kedararas/eat-bmi-coverage-multiomics. Donor-level inputs not included in the public deposits are available from the corresponding author on reasonable request.

## SUPPLEMENTARY MATERIAL

The Supplementary Material for this article can be found online.

## Author Contributions

KA and IE conceived and designed the study. KA acquired the tissue samples and data, measured epicardial fat coverage, performed the analyses, prepared the figures and wrote the manuscript. KR performed the initial transcriptomic analysis of this cohort, including the first comparisons by BMI class and epicardial fat coverage class. SG performed exploratory transcriptomic and metabolomic analyses. AM performed machine-learning analyses of these data. AR supervised SG’s metabolomic analysis. KC mentored the K99 project and supervised the exploratory transcriptomic analyses by KA and SG. IE provided the donor hearts and laboratory resources, funded the metabolomic and lipidomic assays, and mentored KA. All authors critically revised the manuscript and approved the submitted version.

