## Supplementary Materials for "Body mass index, but not epicardial fat coverage, is associated with the molecular state of human epicardial adipose tissue"

Kedar Aras
Department of Physiology and Biophysics
Jacobs School of Medicine and Biomedical Sciences, University at Buffalo
955 Main Street, Room 4126
Buffalo, NY 14203, USA
Phone: 716-887-2930
Email: aras@buffalo.edu

### DETAILED METHODS

#### S1. Donor Human Tissue Procurement

The Institutional Review Board at the George Washington University determined (24 July 2018) that the study does not meet the definition of human subjects research (de-identified donor tissue). Research authorization was also obtained through Washington Regional Transplant Community (WRTC) in Washington, DC. The study was conducted in accordance with the Declaration of Helsinki. In total for this study, we procured 59 de-identified donor human hearts (**Table S1**), however, 6 donor hearts had no tissue available from the basal anterior LV region. The study size was set by tissue availability and no formal sample-size calculation was done. Of that cohort, 48 donors were scheduled for transcriptomics, but 8 failed the QC (EAT RIN $\leq 5.2$) and one more sample ended with a failed library (D55, myocardial library; **Figure S1**). 47 from the cohort were scheduled for metabolomics and lipidomics. However, in case of targeted metabolomics, there were 8 failed myocardial injections. For this study we ended with 39 for transcriptomics, 47 for metabolomics (n=39 for targeted myocardial metabolomics) and lipidomics, 34 for both (**Figure 1C**).

#### S2. Tissue Sampling and EAT Coverage Characterization

Tissue samples were collected from the left ventricular anterior basal region and separated into EAT and myocardium followed by flash freezing and storage at -80 °C for subsequent omic studies. Anterior and posterior EAT coverage was quantified using freehand MATLAB masks drawn on the photographs (by the first author before and independently of any molecular data analysis). EAT coverage was defined as percentage of ventricular surface (below the atrioventricular groove) covered by fat. Thus, EAT coverage = 100 x (1 – exposed-myocardial pixels/ ventricular-surface pixels). We used anterior EAT coverage for analysis in congruence with the tissue collection site. Furthermore, independent checks of the masks against photographs were performed using color classification and returned no gross errors (r 0.86 anterior, r 0.93 posterior; **Figure S2**). In a post-hoc observation, right ventricular (RV) EAT thickness (in mm) was measured for 7 donor hearts from the cohort with EAT coverage information available.

#### S3. Multiomics Data Generation and Design Principles

Adipose and myocardial derived RNA was extracted from frozen samples using QIAZOL Lysis Reagent and purified with Qiagen RNeasy Plus Mini Kit (Qiagen, Santa Clara, California, USA). Ribo-depleted RNA-seq libraries were prepared using the Illumina TruSeq Stranded Total RNA with Ribo-Zero Gold kit (Illumina, San Diego, California, USA). 2 × 101 bp reads were sequenced on an Illumina NovaSeq 6000 at the Children’s Hospital Genomics core (Washington, DC). All 80 libraries were sequenced in one run.

Targeted metabolomics was performed using QTRAP 7500 LC-MS/MS System (SCIEX, MA, USA). Targeted lipidomics was conducted using QTRAP 5500 (SCIEX, MA, USA) with the Lipidyzer panel. The reproducibility and high quality of LC-MS data were ensured by employing internal-standard ratios scaled to pooled QC. Untargeted metabolomics was performed using Waters Xevo G2 QToF (Waters Corporation, Milford, MA, USA).

Each donor had one EAT and one myocardial tissue sample. The two tissue types were analyzed separately. The data was evaluated against BMI (continuous) and EAT coverage (mask-derived). Furthermore, BMI and anterior EAT coverage (continuous) were the primary exposures, whereas posterior EAT coverage was treated as the secondary exposure since tissue samples were collected from the anterior regions. Every model included sex and age as covariates. Additional covariates were included only in named sensitivity analyses. The script documentation headers specified donor sets, gene and feature sets, statistical models with covariates, filtering and significance thresholds, and decision rules before analysis. We chose permutation testing to preserve feature correlation and assess effects on genes, metabolites and lipids by shuffling exposures (e.g., BMI, EAT coverage) among donors, while keeping data fixed.

Significance was set at $\alpha = 0.05$. For genes, multiple testing correction was done using Benjamini–Hochberg[1] reported at $FDR < 0.1$. For gene-program and lysophospholipid permutation tests, the p-value was reported as two-sided, centered on the permutation median. The metabolome and lipidome tests counted nominally associated features, and their p-value was reported as one-sided by construction, as was the combined test. For replication, the evaluation was one-sided in a pre-specified direction with one-sided reported p-value. Bonferroni threshold of 0.017 (0.05/3) across the three primary gene programs and 0.025 (0.05/2) for the two primary programs of the combined test (oxidative phosphorylation secondary).

#### S4. Transcriptomics

Raw sequencing reads were transformed into gene expression matrix using STAR[2] 2.7.8a mapped against Ensembl[3] 104 (GRCh38) for 80 libraries (40 donors x 2 tissue types). QC during quantification included checks for correct strandedness, read depth (with a median of approximately 132 million read pairs: range 93.7 to 188.6 million generated per sample), unique mapping, and sex concordance from XIST and Y chromosome genes. There was one failed myocardial library (D55M). Consequently, donor D55 was removed from analysis and resulting primary set for transcriptomics was 39 donors.

Gene-level tests used DESeq2[4] and program-level tests used limma-voom[5,6] moderated t-statistics. Per tissue analysis was modeled as age, sex, and exposure (BMI or EAT coverage), with age and BMI centered. Low-count genes were removed with edgeR (*filterByExpr*)[7,8]. Multiple testing correction was done using Benjamini–Hochberg reported at FDR $< 0.1$. Given the threshold dependence of gene counts (for BMI, 574 by DESeq2 against 88 by limma-voom), we chose to report results from program-level tests.

We used MSigDB Hallmark[9] (2026.1.Hs via msigdbr 26.1.0) as well as a curated fibrosis list (22 genes), a curated cardiac electrical list (34 genes), and cell marker lists. The gene sets were fixed in advance. Ensembl gene IDs were mapped to gene symbols with org.Hs.eg.db[10] (3.20.0) before gene set testing. The per-gene moderated t-statistic (for BMI or EAT coverage coefficient) was computed using limma-voom and the gene set statistic was calculated as the difference between the average t-statistic of the target gene set and the average t-statistic of all tested genes. The Smith procedure was employed for the analysis.[11] This entailed EAT coverage (anterior) or BMI regression isolating the exposure parts explained by age and sex covariates. The residuals, which the covariates could not predict, were shuffled among donors and added back to the fitted values to ensure that age and sex structure remained locked to each donor. The data was fixed to preserve gene-gene correlations. The model was refitted to produce new gene set statistics for each permutation, which formed the null distribution. We used 2000 permutations for BMI and 500 for EAT coverage (anterior). The p-value was reported as two-sided, centered on the permutation median. The coverage models for each tissue type used for analysis included anterior EAT coverage, anterior EAT coverage adjusted for BMI, and posterior EAT coverage.

Trimmed Mean of M-values (TMM)[12] normalized log2-Counts per Million (log2-CPM) was used to calculate program scores and evaluate their correlations across each tissue type. The TMM log2 CPM matrix was residualized for each gene on age and sex to account for the confounding demographic variables. To normalize the expression scale, we Z-score scaled the residualized matrix across donors, and the program score was computed as mean z over the genes within each set. Furthermore, the program score was correlated against exposure using Pearson correlation r with 95% CI.

EAT and myocardial tissue coupling was evaluated using each donor’s EAT inflammatory (as well as macrophage markers and adipogenesis) and myocardial remodeling (structural, electrical, stress, inflammatory, and metabolic) scores by calculating the Pearson r with 95% CI. We implemented a background null by evaluating the same EAT score against 2000 random myocardial gene sets of equal size to determine whether EAT score tracked myocardial programs more closely than random myocardial gene sets. Covariate robustness check was performed by adding covariates singly and jointly (BMI, cause of death, library quality [unique mapping % and no-feature read fraction], and cross-tissue composition markers; singly also comorbidities, admixture indicators and anterior coverage). In addition, a robustness check was performed with leave-one-donor-out (LOO) validation.

Tissue composition was analyzed by using marker scores from the single nucleus epicardial adipose reference (10.5281/zenodo.22911326)[13]. Each reference group was subjected to a two-step validation protocol. First, reference stability (leave-one-subject-out) validation was done in 20 reference subjects with the markers chosen without the subject being scored. The score from each group’s markers was correlated against the true share of each subject’s counts (Pearson threshold of $r \geq 0.6$). Second, coherence of the marker set (mean pairwise correlation of its genes) was computed across the 39 donors. The marker set was compared against 1000 random gene sets of the same size to determine if the group was coherent (exceeded the $95^{th}$ percentile of the random sets). If a group failed the coherence validation, the group’s tests were not interpreted. The adipogenic and fatty-acid program scores were adjusted for the adipocyte score, which allowed us to compare BMI signal with adipocyte content. We tried fraction estimation using deconvolution, but the results did not transfer to bulk tissue RNA data, so the approach was discarded.

We ran a sensitivity analysis using checks including T2T-CHM13[14] reference, $n=40$ donors (D55 was included for EAT only), and the risk factor analysis (hypertension and CAD; **Figure S3**). BMI results were adjusted for hypertension and CAD. The analysis was repeated without donors with structural heart disease (6 transcriptome donors excluded, $n=33$ donors). In addition, groups with BMI $\geq 30$ ($n=17$) and BMI $< 25$ ($n=10$) were analyzed as a group contrast (BMI $\geq 25$ and BMI $< 30$, $n=12$, were left out). BMI was capped, ranked and logged, and the analysis included checks without D57, and then without D57 and D10 (BMI $> 41$). Coverage results were repeated with posterior EAT coverage, with adjustments for BMI, and without donors with structural heart disease ($n=32$; **Figure S4**).

We conducted replication and combined testing against 3 other cohorts including GSE263644 (continuous BMI), GSE179455, and GSE125856 (groups with and without obesity). We implemented a per-cohort permutation null test to compute the same set statistic independently within each cohort (BMI within batch and group labels within platform). Each cohort’s statistic was standardized against its own permutation null, $z = (\text{observed} - \text{null mean})/\text{null SD}$. Stouffer’s Z-score method[15] weighted by $\sqrt{n}$ was used to aggregate the per-cohort empirical statistics (p from the permutation null of the combined statistic). To enforce directional consistency, the evaluation was one-sided in a pre-specified direction (lower with adiposity) with one-sided reported p-value. In addition, Bonferroni threshold of 0.025 was enforced across the primary gene programs including adipogenesis and fatty acid metabolism.

#### S5. Targeted Metabolomics and Lipidomics

The core’s workbooks were reparsed and verified against the Workbench portal (ST005210). Eight myocardial metabolomics injections were excluded as failed measurements due to the sample’s overall signal dropping total signal 86-fold to 312 fold lower than the other samples. Moreover, the profile correlation for these samples with others was near zero. The same donors had normal signals for lipidomics. Metabolites cleaning step entailed collapsing duplicate measured compounds (two ion modes or two transitions) by picking one with the lowest pooled-QC Coefficient of Variation (CV), followed by performing a per-sample median normalization on the $\log_2$-transformed feature matrix. This step resulted in 349 remaining EAT features. Lipids cleaning step utilized the core’s class specific internal standard normalized, QC scaled values as the primary values. Three non-lipid rows were removed including internal standards, dimethylarginine, and cholesterol. Lipids cleaning resulted in 753 EAT species and 20 classes.

Differential metabolomics and lipidomics analysis per tissue was run using per-sample median normalized $\log_2$ values (metabolites only) with limma (which calculates moderated t-test by shrinking each feature’s variance towards a common value) and controlling for age, sex, and exposure. We performed statistical inference on the global signal strength of our data, by testing whether the observed count of nominally associated features ($p < 0.05$) was significantly higher than would be expected by random chance (the permutation null). For the lipids this was done by shuffling (1000 times) the entire covariate block (age, sex, and exposure with BMI included in the block only in coverage-adjusted-for-BMI variant) as an intact row (donor row permutation), while keeping the metabolite data completely fixed to construct an empirical null distribution and preserve correlation among lipids. The targeted metabolites shuffled the exposure and the Smith procedure gave the same conclusions (targeted metabolites p 0.022 against 0.021 published; lipids 0.18 and 0.18; untargeted 0.014 and 0.010; LPC/LPE set 0.006 and 0.006). FDR counts for the coverage analysis of EAT metabolome were reported but were fragile as they fell to 0 without median normalization or without structural disease donors. Consequently, FDR counts are not the basis of the claims made in this study. To extend the analysis to structural class level, individual lipid log2 values were averaged within each lipid class per sample. These class level values were then passed through the per-tissue limma model and 1000-run donor-row permutation test. LPC and LPE were the pre-specified classes.

To verify the stability and generalizability of our findings, we conducted sensitivity and robustness testing that entailed tests including testing normalization variants, adjusting for BMI covariate, executing a leave-one-donor-out (LOO) validation, posterior EAT coverage tested as the exposure, and excluding donors with structural heart disease.

#### S6. Untargeted Metabolomics

XCMS[16] full feature tables (4,876 EAT features and 2,510 myocardial features) were processed using a custom-rebuilt run-to-donor mapping and entailed joining the raw XCMS feature table with the physical Run Sheet and Randomization list. The workflow entailed first replacing the zero or missing values with half the feature’s minimum (0.1% of EAT values and 0.02% of myocardial values were below detection and replaced, and applying the 80% detection rule did not change the result). Next, QC-LOESS drift correction[17] was applied to raw data, correcting for injection-order variations by fitting a local regression separately for each feature to the pooled QC samples. Each feature’s raw intensity was then divided by its trend and rescaled to its QC mean. This was followed by quantile normalization across all donor samples to align the overall distribution of feature intensities across donors for comparison. Finally, the data was transformed to logarithmic scale ($Log_2$). The processing-order robustness was tested by transforming raw to logarithmic scale prior to drift correction and quantile normalization, which yielded the same result.

Statistical inference was evaluated like that for targeted data with per-tissue limma model and 500-run permutation test (shuffling the exposure, same scheme as the targeted metabolites). Furthermore, per-sample total intensity fell with EAT coverage (moderate negative correlation r -0.39), which suggested a composition caveat (biological or technical artifact). To resolve this, we ran variants with drift correction turned on, skipping quantile normalization, and inserting sample total intensity as a covariate and found that the excess fell to chance level (1048 -> 217 against a chance expectation of 244, permutation p 0.36). Furthermore, the adipocyte score had no effect and the lysophospholipid feature set weakened from -1.98 to -1.21 (p 0.08). Even so, the lysophospholipids maintained partial r -0.30.

Human Metabolome Database (HMDB 5.0[18], All Metabolites structures) (www.hmdb.ca) and LIPID MAPS[19] (www.lipidmaps.org, downloaded 27 October 2026) were used for accurate mass-based putative identification of metabolites. Annotation parameters included an accurate mass match within a 10 ppm window, utilizing five positive and four negative adduct configurations (Positive [M+H]+, [M+Na]+, [M+NH4]+, [M+K]+, [M+H-H2O]+; Negative [M-H]-, [M+HCOO]-, [M+Cl]-, [M-H-H2O]-) and was performed at MSI Level 3[20].

MSE fragment check (all-ion fragmentation, recorded at low and high collision energy) was performed by converting two MSE runs per mode (2 positive, 2 negative) using msconvert[21] (ProteoWizard, version 4). After conversion, the fragment search entailed looking for the class headgroup fragment co-eluting with each candidate. To reduce false positive annotations caused by co-eluting chemical backgrounds, we enforced a threshold rule that the class headgroup fragment must have a chromatographic apex within 0.05 minutes of the precursor and peak-shape profile correlation $r \geq 0.8$. In addition, we compared the target fragment’s co-elution metrics against all other features in the same window. This led to confirmation of 10 lysophospholipid species at class-level MSI Level 2 (**Table S2**). The 88 LPC/LPE-candidate features were tested as a set against EAT anterior coverage with the same set statistic as the gene programs. The coverage was shuffled among donors 1000 times with a two-sided p-value. The test was run in all donors with coverage (n=44) and in donors without structural heart disease (n=38). Furthermore, 11 lysophospholipid-handling genes were tested against EAT coverage using permutation p-values coupled with Bonferroni correction to guard against false positives.

#### S7. Software, Data and Code Availability

The multiomics raw and processed datasets are deposited in public repositories including GEO Accession GSE334029, and Metabolomics Workbench ST005210 (DOI: 10.21228/M80G47). The data analysis environments include R (4.4.1), Python (3.9.6), numpy 2.0.2, scipy 1.13.1, statsmodels 0.14.6, scikit-learn 1.6.1, matplotlib 3.9.4, openpyxl 3.1.5, Pillow 11.3.0, lxml 6.1.1. Core libraries and packages used include DESeq2 (1.46.0), limma (3.62.2), and edgeR (4.4.2), msigdbr (26.1.0), org.Hs.eg.db (3.20.0), ProteoWizard (4.0). The complete statistical pipeline including pre-specified script headers, design matrices, and custom gene lists is available on request.

#### S8. AI Use

Claude (Anthropic) was used to develop the code for analysis, data verification, and plotting. The upstream processing (read alignment, XCMS, the core’s quantitation) was not AI-assisted. All AI code was tested and verified by the authors, who take full responsibility for the content of this manuscript.

### SUPPLEMENTARY TABLES

#### Table S1. Donor metadata

Metadata for the 59 donors is available in the Supplementary Data file “Supplementary Data - donor metadata.xlsx”.

**Table S2. Epicardial-fat untargeted features with a lysophospholipid head group confirmed by co-eluting MSE fragments**

| Species (accurate mass) | Ion mode | m/z | RT (min) | Adduct | Error (ppm) | LIPID MAPS ID | Fragment co-elution r | Coverage logFC | Coverage P |
| --- | --- | --- | --- | --- | --- | --- | --- | --- | --- |
| LPC 16:0 | − | 540.3300 | 6.73 | [M+HCOO]- | -1.4 | LMGP01050018 | 1.00 | -0.041 | 0.006 |
| LPC 16:0 | + | 496.3399 | 6.64 | [M+H]+ | +0.3 | LMGP01050113 | 0.95 | -0.047 | 0.006 |
| LPC 18:0 | − | 568.3609 | 7.48 | [M+HCOO]- | -2.1 | LMGP01050026 | 0.99 | -0.039 | 0.003 |
| LPC 18:0 | + | 524.3715 | 7.35 | [M+H]+ | +0.8 | LMGP01050026 | 0.99 | -0.049 | 0.002 |
| LPC 18:1 | − | 566.3450 | 6.83 | [M+HCOO]- | -2.6 | LMGP01050079 | 0.98 | -0.046 | <0.001 |
| LPC 18:2 | − | 564.3311 | 6.36 | [M+HCOO]- | +0.8 | LMGP01050034 | 0.99 | -0.034 | 0.004 |
| LPC 18:2 | + | 520.3403 | 6.27 | [M+H]+ | +1.0 | LMGP01050034 | 0.97 | -0.029 | 0.013 |
| LPC 20:4 | − | 588.3318 | 6.37 | [M+HCOO]- | +2.0 | LMGP01050140 | 0.97 | -0.047 | 0.001 |
| LPC 20:4 | + | 544.3408 | 6.28 | [M+H]+ | +1.9 | LMGP01050140 | 0.90 | -0.045 | 0.003 |
| LPC 22:6 | + | 568.3406 | 6.27 | [M+H]+ | +1.5 | LMGP01050056 | 0.85 | -0.039 | 0.047 |
| LPE 16:0 | − | 452.2774 | 6.71 | [M-H]- | -1.9 | LMGP02050036 | 0.95 | -0.046 | 0.002 |
| LPE 18:0 | − | 480.3091 | 7.46 | [M-H]- | -1.0 | LMGP02050001 | 1.00 | -0.048 | 0.002 |
| LPE 18:2 | − | 476.2773 | 6.36 | [M-H]- | -2.0 | LMGP02050011 | 0.81 | -0.026 | 0.013 |
| LPE 20:4 | + | 502.2936 | 6.26 | [M+H]+ | +1.6 | LMGP02050052 | 0.88 | -0.017 | 0.105 |

Full annotation of all 4,876 epicardial-fat features, the 88 LPC/LPE candidates with their MSE result, and the class summary is available in the Supplementary Data file "Supplementary Data - untargeted annotation, epicardial fat.xlsx"

### SUPPLEMENTARY FIGURES

**Figure S1**

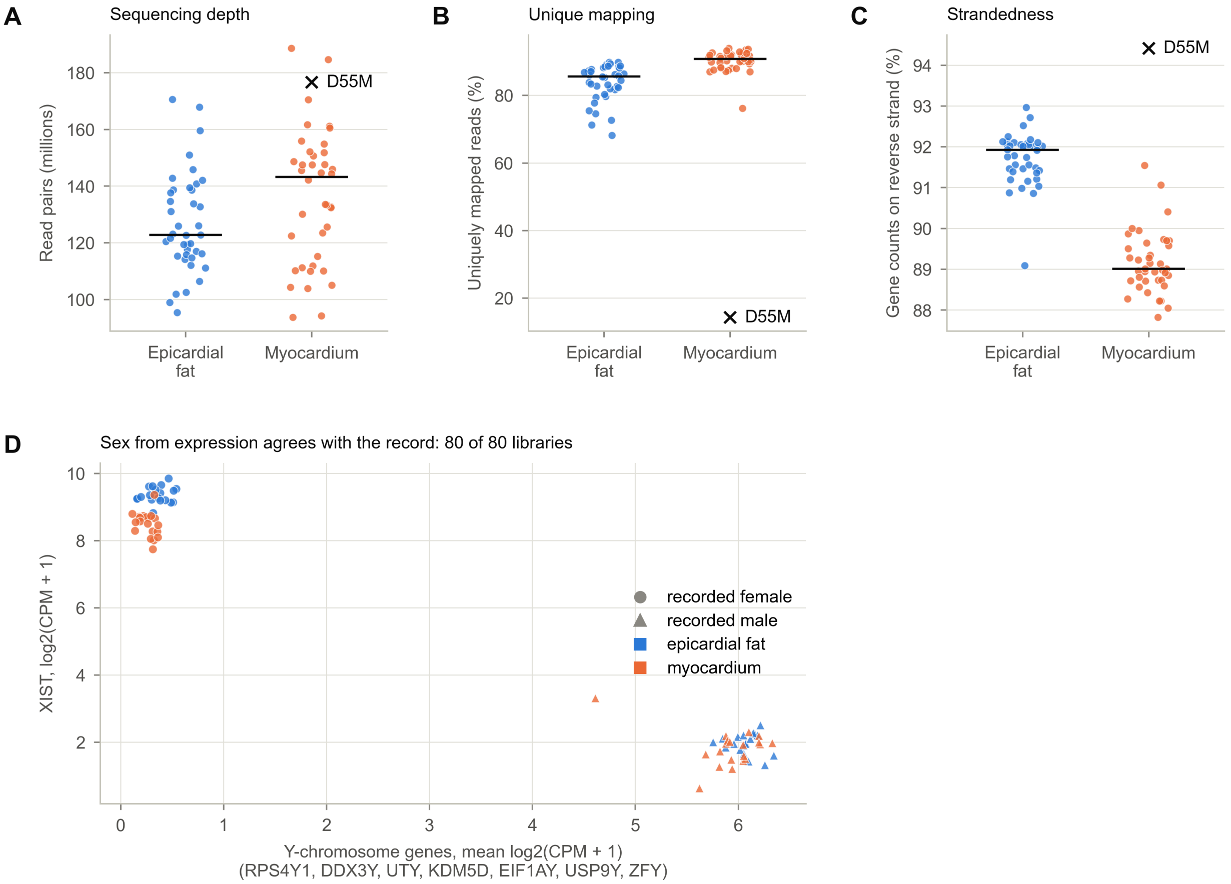



**Figure S1. Transcriptome QC**

80 libraries were sequenced from 40 donors, each with a fat and cardiac tissue sample. **A)** Median sequencing depth of 122.7 million read pairs in epicardial fat, and 143.2 million read pairs in cardiac tissue (2 x 101 bp). **B)** Uniquely mapped reads accounted for median of 85.6% in EAT and 90.7% in cardiac tissue. **C)** Reverse stranded gene counts included 91.9% of EAT and 89.0% of cardiac tissue stranded libraries. **D)** Biological sex was inferred from XIST and Y-chromosome genes (RPS4Y1, DDX3Y, UTY, KDM5D, EIF1AY, USP9Y, ZFY) and agreed with the record for 80 of 80 libraries. There was one failed cardiac library preparation (D55M) with 14.3% unique mapping. Consequently, it was excluded from the analysis and the primary set for transcriptomics had 39 donors.

**Figure S2**

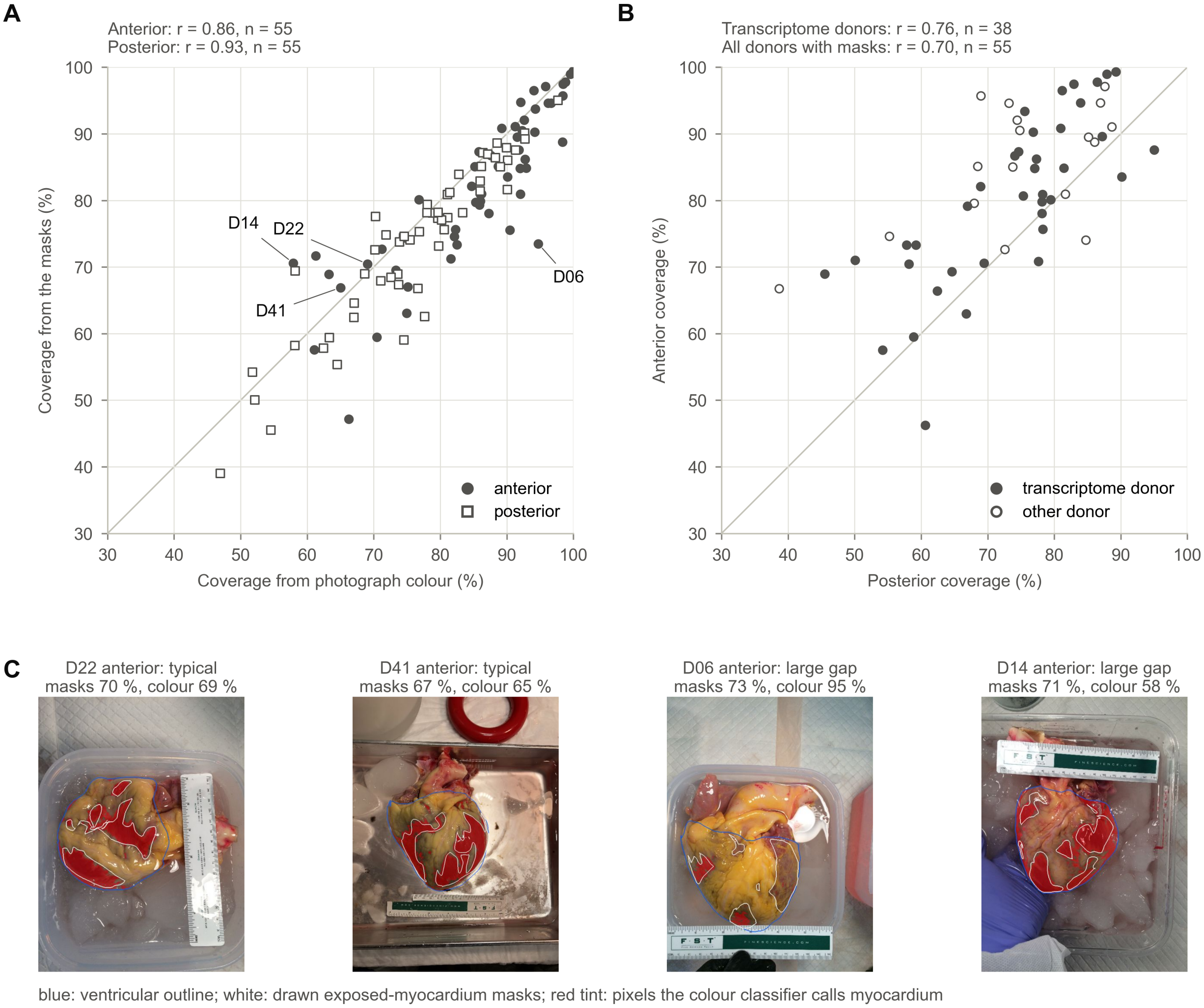


**Figure S2. Epicardial Adipose Tissue (EAT) Coverage Measurement**

**A)** EAT coverage from the manually derived masks (the values used in every analysis) against the coverage from an automated color classification of the same pictures (r 0.86 anterior and 0.93 posterior, n 55). **B)** Correlation between anterior and posterior EAT coverage across transcriptome donors (r 0.76, n=38) and the entire cohort (r 0.70, n=55). **C)** Overlays for two typical hearts, D22 (EAT coverage mask 70%, color 69%) and D41 (mask 67%, color 65%), and the two largest anterior EAT coverage disagreements, in opposite directions, D06 (mask 73%, color 95% which was too high) and D14 (mask 71%, color 58% which was too low). The four donors are labeled in Panel A. Typical agreement across 55 donors includes median difference of 3.8 points (anterior) and 3.0 points (posterior). The gaps were associated with color classifier errors including texture, shadow, thin fat over muscle. Consequently, manually derived masks were the basis for the analysis.

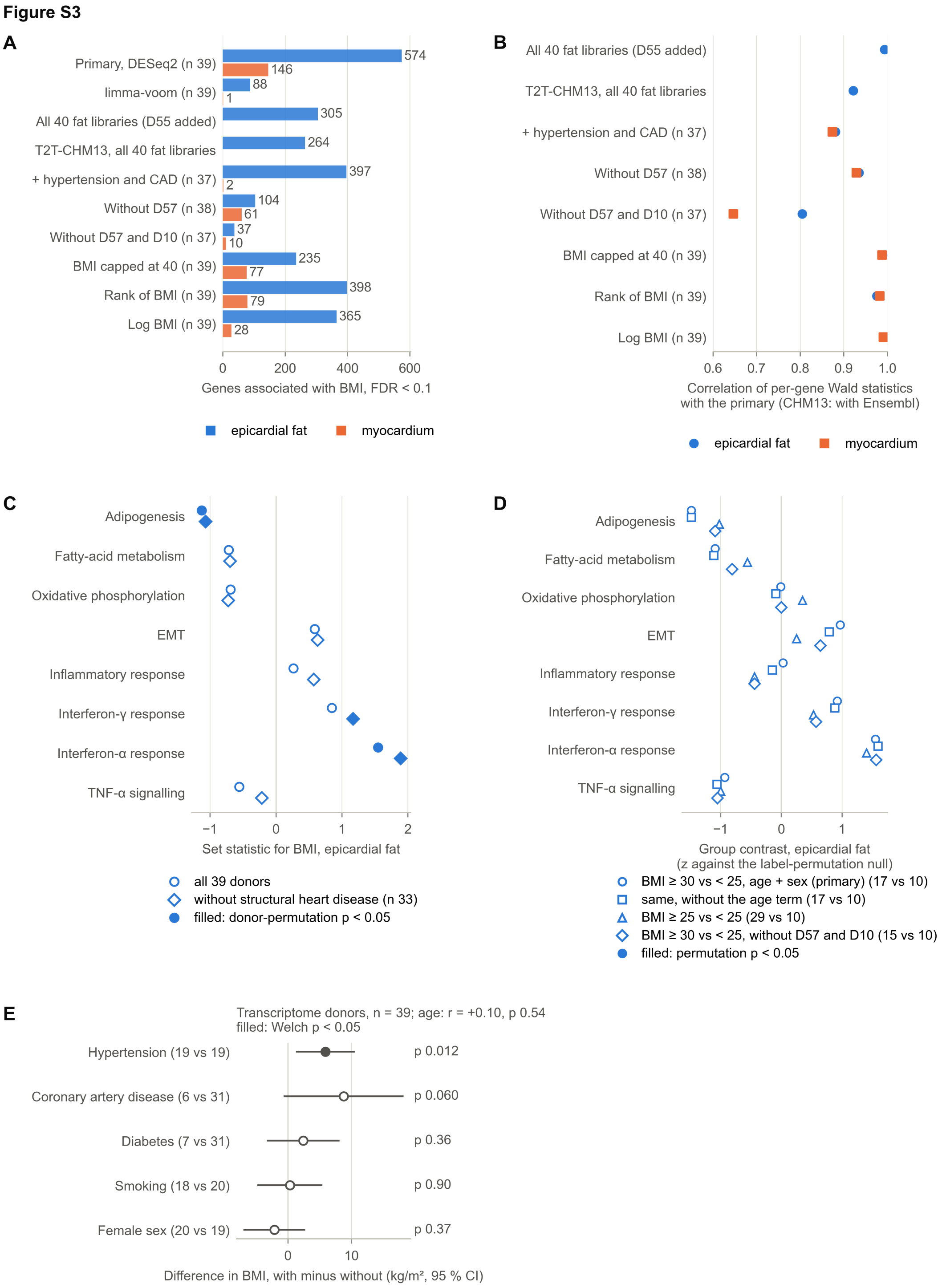


#### Figure S3. BMI Sensitivity

**A)** Gene counts at FDR < 0.1 (threshold and model-dependent) for EAT and myocardium. The primary BMI model DESeq2 identified 574 (EAT) and 146 (myocardium) genes at FDR < 0.1. With hypertension and CAD added as covariates, 397 EAT genes remain but only 2 myocardial genes. **B)** Per-gene Wald statistics correlate with the primary BMI model (DESeq2, n=39) in EAT at 0.81 to 0.99, myocardium 0.65 to 0.99. The lowest is without D57 (BMI 48.8 $kg/m^2$) and D10 (BMI 41.2 $kg/m^2$) for EAT (0.81) and myocardium (0.65). Per-gene statistics from CHM13 and Ensembl correlated at r 0.92 (all 40 fat libraries). **C)** Without structural disease (n = 33), adipogenesis (p 0.029) and fatty-acid metabolism (p 0.080) were essentially unchanged from all 39 donors included (p 0.031 and p 0.082 respectively). **D)** Group contrast (BMI ≥ 30 $kg/m^2$, n=17; BMI <25 $kg/m^2$, n=10) showed inflammatory response (p 0.95), TNF-α (p 0.36, opposite direction), interferon- γ (p 0.40), and interferon-α (p 0.13). GSE179455 inflammatory result (higher inflammation in the obesity group) could not be reproduced with our data. **E)** BMI association with hypertension (p 0.012, n = 19 of 38), CAD (p 0.060, n = 6 of 37), diabetes (p 0.36, n = 7 of 38), smoking (p 0.90, n = 18 of 38), age (p 0.54, n=39), and sex (p 0.37, n=39, female=20, male=19). Donors with hypertension (+5.89 $kg/m^2$, p 0.012) had higher BMI. CAD showed a larger difference (+8.76 $kg/m^2$, p 0.060, n = 6) that was not significant.

**Figure S4**

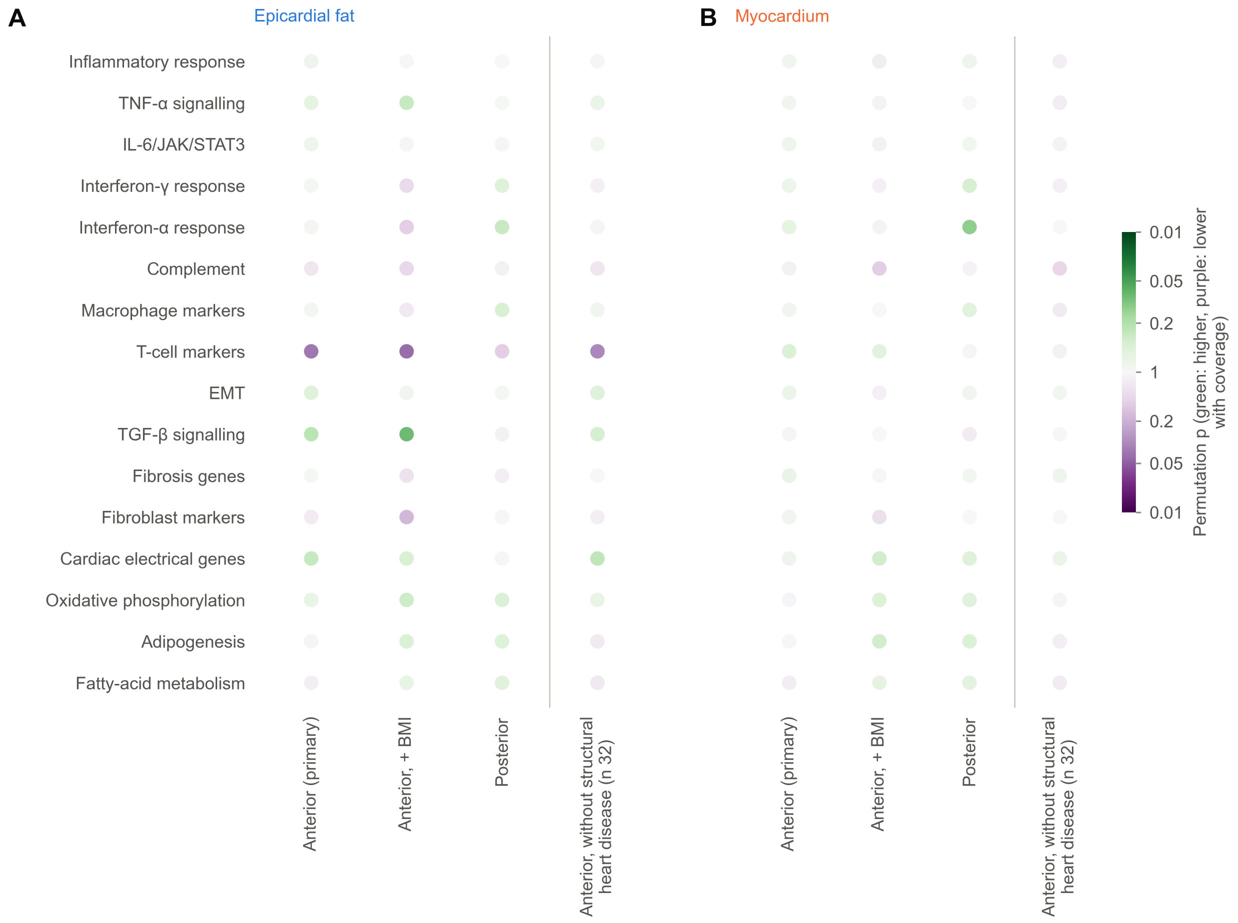


#### Figure S4. EAT Coverage Sensitivity

Sensitivity analysis comprised 128 tests (2 tissues x 16 programs x 4 analyses) including anterior, anterior adjusted for BMI, posterior, and anterior without structural heart disease. **A)** EAT and **B)** Myocardial sensitivity, with none reaching significance $p < 0.05$. EAT T-cell markers was the lowest at (p 0.062 to 0.094, negative) and TGF-β adjusted for BMI (p 0.082, 0.23 unadjusted) was not significant. Near-threshold values were fewer than would be expected by chance. Color = Signed significance (-log10 of the permutation p, green where the program is higher and purple where the program is lower with coverage). The color saturates at p 0.01. Vertical line separates all donors from the analysis without structural heart disease (n=32). EAT coverage was mask derived.

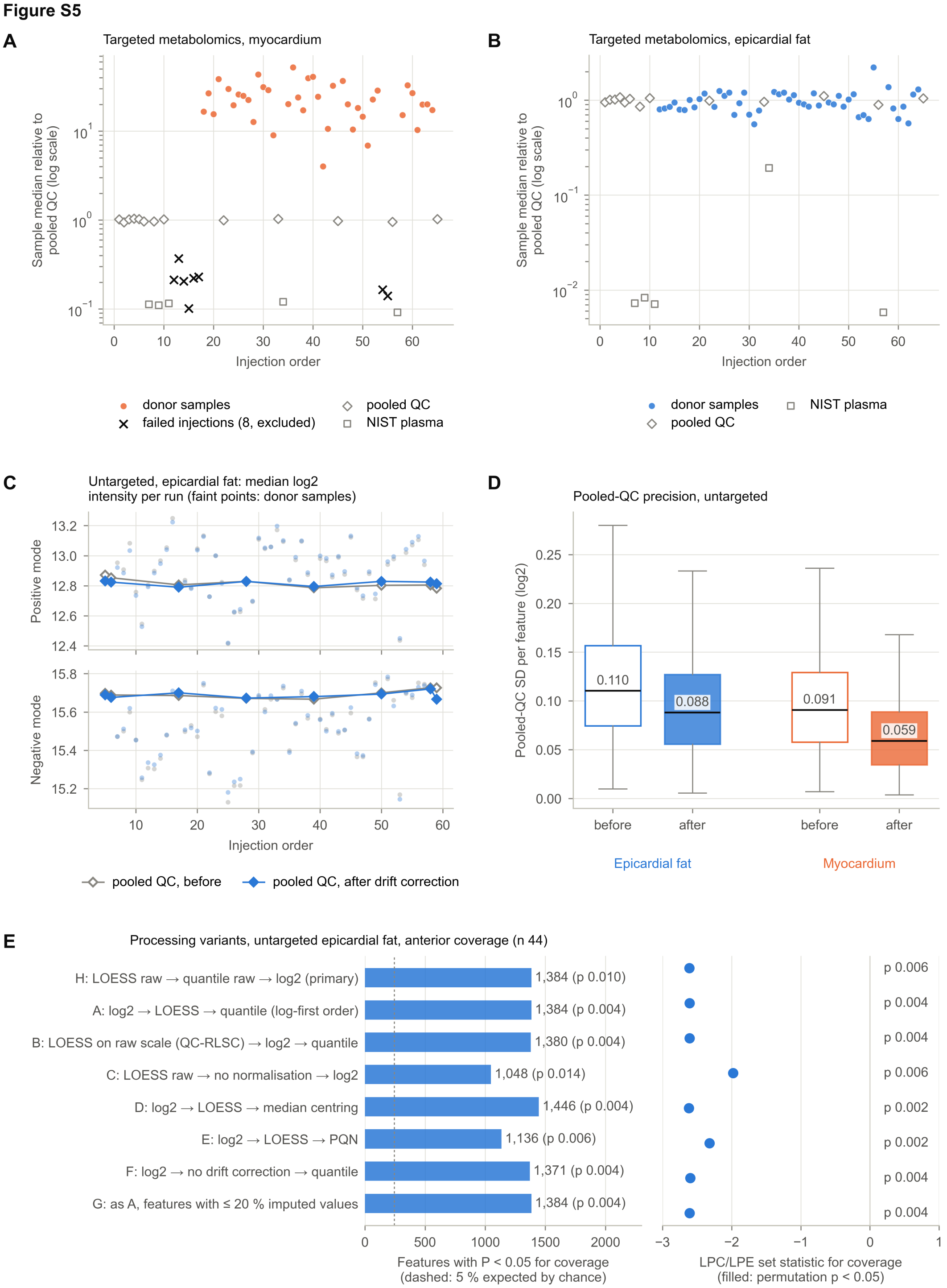


#### Figure S5. Metabolomics QC

Sample medians relative to pooled QC by injection order in **A)** Myocardial target run (8 injections were median intensity 61 to 222-fold below other samples’ median and were excluded leaving 39 myocardial samples) and **B)** Epicardial fat target run, which was uniform. Pooled QC 13 and NIST plasma 5 per run. **C)** Untargeted epicardial fat median log2 intensity per run with pooled QC before and after LOESS drift correction for both ion modes. **D)** Pooled-QC SD per feature (log2) before and after drift correction for fat (median 0.110 → 0.088) and myocardium (median 0.091 → 0.059). **E)** Eight processing variants give the same coverage result. Primary approach (H) showed 1384 of 4876 nominal features (p 0.010) with LPC/LPE set statistic at -2.61 (p 0.006). The other seven variants show results for nominal features 1048 to 1446 (p 0.004 to 0.014) and LPC/LPE statistic -1.98 to -2.62 (p 0.002 to 0.006).

**Figure S6**

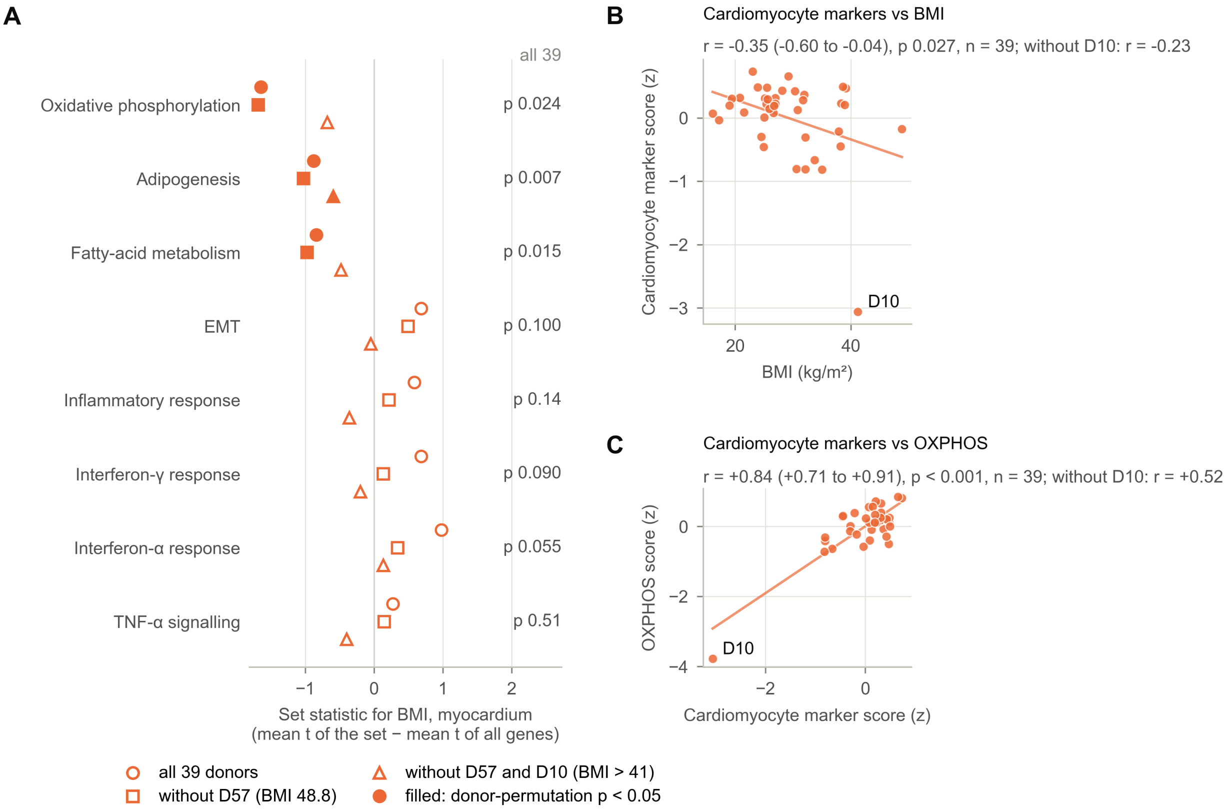


#### Figure S6. Myocardium and BMI

**A)** Myocardial metabolic programs including oxidative phosphorylation (p 0.024), adipogenesis (p 0.007), and fatty acid metabolism (p 0.015) were lower with higher BMI. Adipogenesis was significant (p 0.046) even without D57 (BMI 48.8) and D10 (BMI 41.2). **B)** Cardiomyocyte marker score (mean z of TNNT2, MYH6, MYH7, ACTC1, TNNI3, MYL2, and NPPA) against BMI (r -0.35, 95% CI -0.60 to -0.04, p 0.027, $n = 39$). Without D10, r was -0.23. **C)** Oxidative phosphorylation score tracks cardiomyocyte content (r 0.84, 95% CI 0.71 to 0.91). Without D10 r was 0.52.

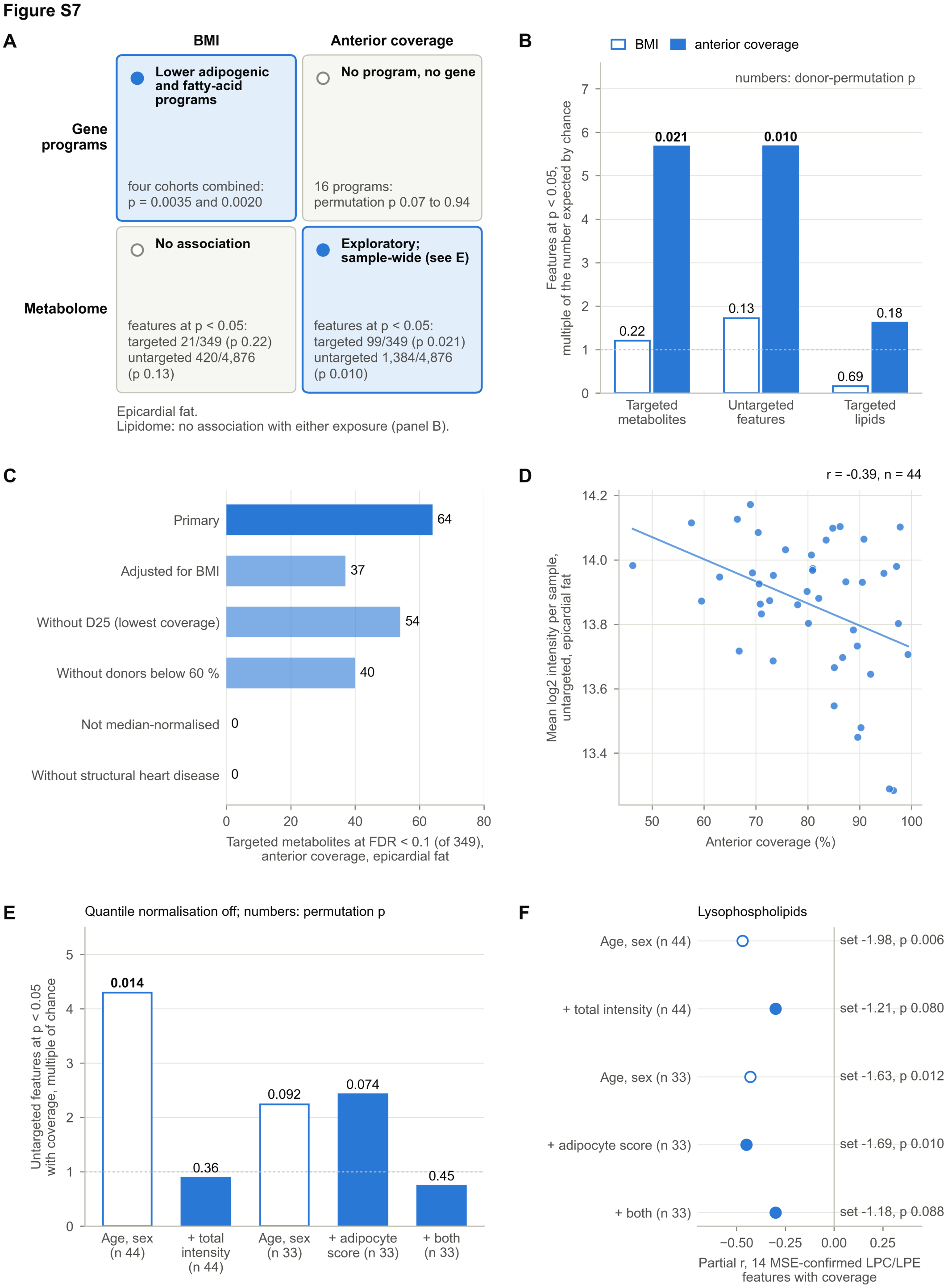


**Figure S7. Multiomics and Exposures (BMI and EAT Coverage)**

**A)** 2 x 2 summary. For gene programs, higher BMI associated with lower adipogenic and fatty acid programs. EAT coverage association with gene programs (or genes) was not statistically significant. **B)** Nominally associated features as a multiple of chance (donor-permutation p, BMI n = 47, EAT coverage n = 44) across Targeted metabolites (BMI: 21/349 p 0.22, EAT coverage: 99/349 p 0.021), Untargeted features (BMI: 420/4876 p 0.13, EAT coverage: 1384/4876 p 0.010), and Targeted Lipids (BMI: 6/753 p 0.69, EAT coverage: 61/753 p 0.18). **C)** Targeted Metabolites at FDR < 0.1 for EAT coverage. Primary (64), Adjusted for BMI (37), without D25 (lowest coverage, 54), without donors below 60% EAT coverage (40), not median normalized (0), and without structural heart disease (0). **D)** Mean log2 intensity per sample falls with coverage (r -0.39, n=44). **E)** With total intensity as a covariate (quantile normalization skipped), the untargeted excess falls from 1048 (p 0.014) to 217 (p 0.36), considered chance level. In the 33 donors with adipocyte score, the excess was 547 unadjusted (p 0.092) and 592 after adjusting for adipocyte score (p 0.074). It was 181 with total intensity and adipocyte score together (p 0.45). So adipocyte content does not explain the excess, rather, sample-wide intensity does. **F)** 14 MSE-confirmed lysophospholipids keep their direction with partial r -0.47 → -0.30. The set statistic for 88 LPC/LPE candidate features fell from -1.98, p 0.006 → -1.21, p 0.080.

**Figure S8**

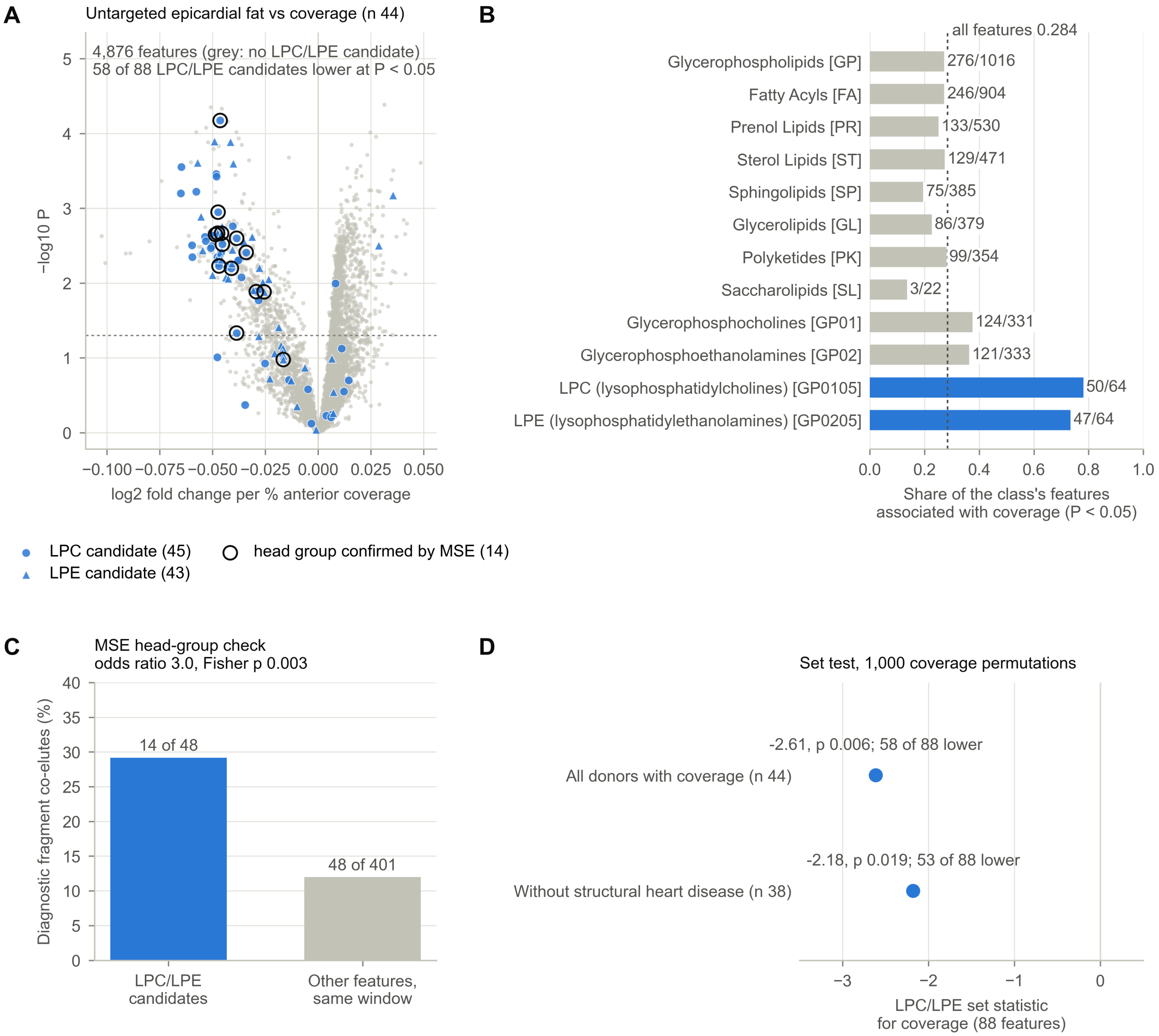


**Figure S8. Untargeted Annotation: Lysophospholipids**

**A)** Volcano plot for EAT anterior coverage (4876 features). 88 LPC/LPE candidates (45 LPC, 43 LPE) with 58 of 88 lower at $p < 0.05$. **B)** Share of each class’s features associated with EAT anterior coverage, against 0.284 overall. LPC 50/64 (odds ratio 9.3, FDR $2 \times 10^{-14}$). LPE 47/64 (7.2, FDR $5 \times 10^{-12}$). Most classes sit at or below the overall share. Sphingolipids and glycerolipids were lower. **C)** MSE head-group fragments co-elute for 14 of 48 scored candidates against 48 of 401 control features in the same retention window (odds ratio 3.0, Fisher p 0.003). **D)** LPC/LPE set test statistic for EAT anterior coverage (1000 permutations) was -2.61, p 0.006 (all 44 donors) and -2.18, p 0.019 without structural heart disease (38 donors).

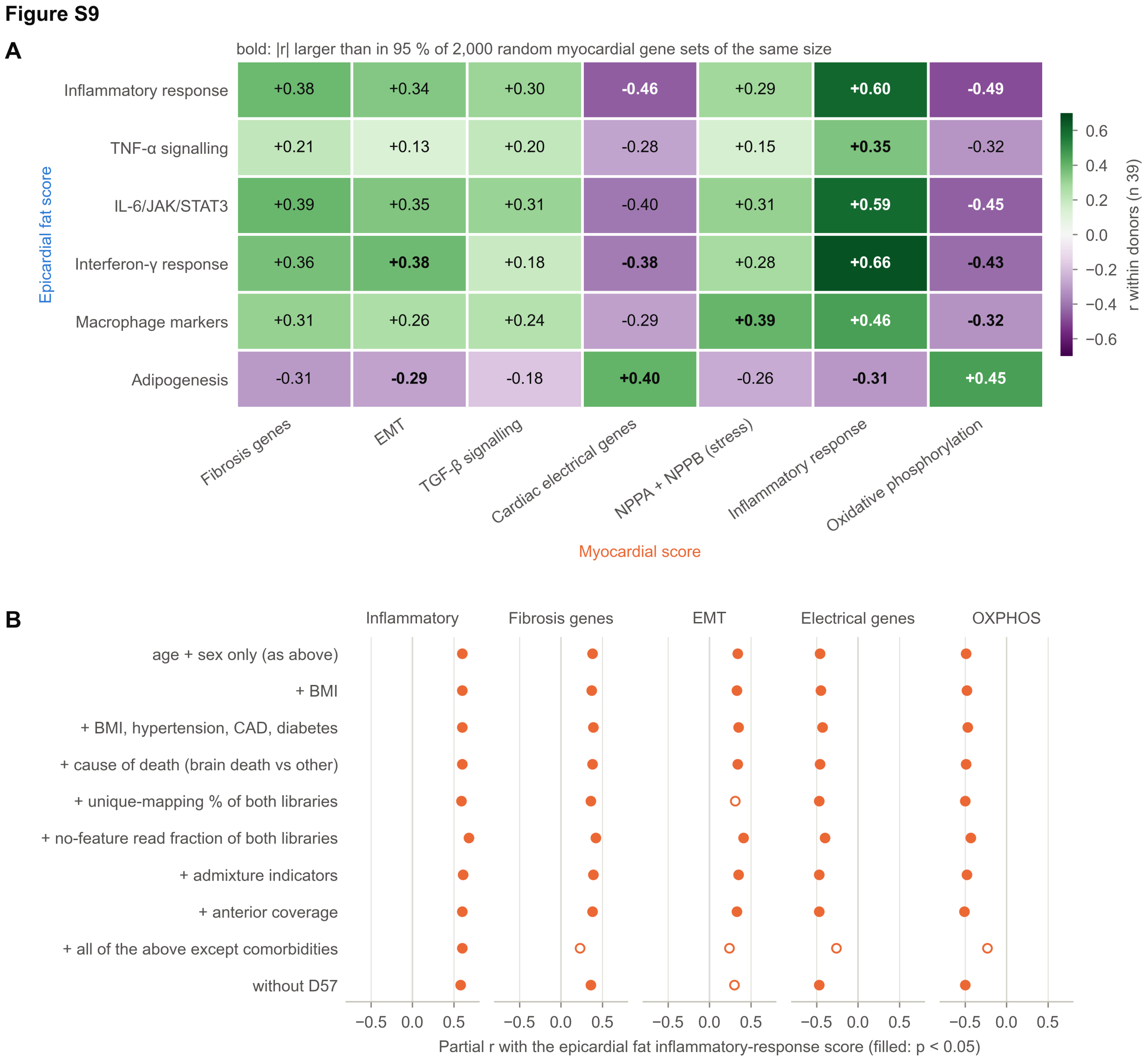


#### Figure S9. Coupling Matrix and Robustness

**A)** EAT and Myocardial Coupling matrix with 42 pairs including 6 EAT scores and 7 Cardiac scores (r from -0.49 to 0.66). 17 of 42 pairs exceeded 95% of 2000 random myocardial sets. The fat inflammatory, IL-6, interferon- γ, and macrophage scores were higher with myocardial inflammatory scores (0.46 to 0.66). In addition, fat adipogenesis score was higher with myocardial electrical and oxidative scores. **B)** Single and joint covariate adjustments showed that the inflammatory response coupling stayed at 0.58 to 0.68 under every adjustment. Fibrosis, EMT, electrical and oxidative pairs fell with $|r|$ 0.23 to 0.26 (p 0.16 to 0.22) with eight covariates. EMT dropped below significance at p 0.064 with unique mapping % alone and without D57 (p 0.063).
